# A Spinal Circuit Safeguarding Urinary Continence

**DOI:** 10.64898/2026.12.08.772205

**Authors:** Andrea M. Sartori, Nataliya Klymko, Richard Lee, Elijah D. Lowenstein, Marcelo D. Carattino, Guadalupe Manrique-Maldonado, Anne M.J. Verstegen

## Abstract

Urinary continence is actively maintained: as the bladder fills, spinal circuits must prevent leakage until brain centers initiate voiding. The identity of the spinal neurons that safeguard continence remains unknown. Here we generated an atlas of cell types and neuronal subtypes in the lumbosacral spinal cord, a region that controls bladder, bowel, and sexual function. By integrating this atlas with spatial transcriptomics and activity-dependent neuronal labeling, we identified a distinct population of excitatory neuromedin-S (Nms)-expressing neurons in the dorsal gray commissure, along with their counterparts in the human sacral cord. Nms⁺ neurons receive peripheral sensory and descending brain inputs and collectively target external urethral sphincter motor neurons and sympathetic preganglionic neurons. Silencing these neurons caused pervasive urinary leakage, whereas activation promoted urine storage and rapidly evoked robust sphincter contraction. Together, these findings identify a spinal population that coordinates somatic and autonomic outflow to maintain continence.

## INTRODUCTION

The lower urinary tract (LUT) fulfills two opposing functions: storing urine without leakage and emptying the bladder when appropriate. During bladder filling, spinal reflexes maintain external urethral sphincter (EUS) activity to preserve continence, whereas voiding requires coordinated bladder contraction and sphincter relaxation mediated by descending projections from the brain^1,2^.

The lumbosacral spinal cord coordinates LUT function by integrating sensory information from the LUT with descending input from the brain to regulate autonomic and somatic motor activity^2–4^. As the bladder fills, sympathetic outflow promotes bladder quiescence and contributes to outlet resistance, while the guarding reflex progressively increases EUS motor neuron firing in response to bladder and urethral afferent input^1,2,5,6^. Continence therefore depends on sustained motor output rather than passive mechanical closure, and requires striated and smooth muscle to work in opposite directions throughout filling. Disruptions to this output can cause urinary incontinence, which affects up to 45% of adults^7^, ranks among the most disabling lower urinary tract symptoms^8,9^, and costs billions of dollars worldwide annually^10,11^.

Although the motor neurons innervating the EUS have long been identified, the spinal circuitry underlying the guarding reflex remains largely unresolved. Within the sacral dorsal gray commissure, the only component of LUT control described so far is inhibitory. These interneurons receive direct input from the pontine micturition center^12,13^, and electrical stimulation of the region relaxes the EUS in cats^14^, consistent with a role in outlet relaxation during voiding. No excitatory population has been shown to maintain sphincter activity during storage. Identifying them has been difficult for anatomical reasons: within a few millimeters, the lumbosacral cord contains circuits governing urinary, colorectal, and sexual function^15–17^, and individual neurons frequently serve more than one system. For example, visceral and somatic afferents converge onto single neurons near the sacral central canal^18^; lamina X neurons receive high-threshold primary afferent input^19^, and colorectal and bladder afferents share dorsal root ganglion neurons and provide convergent synaptic input to spinal neurons^20,21^. Thus, anatomical position alone does not predict what a neuron in these segments does.

Molecular markers offer an alternative means of identifying these neurons and provide the genetic access needed for circuit manipulation. However, existing transcriptomic atlases of the mouse spinal cord have predominantly focused on lumbar and more rostral segments, and none links transcriptional identity to activity during bladder filling or voiding^22–26^. The human data are similarly drawn mostly from lumbar tissue and contain few neurons, leaving the sacral segments largely uncharacterized^27,28^.

Here we generated a spatially resolved cell atlas of the mouse lumbosacral spinal cord by combining single-nucleus RNA sequencing with Visium HD spatial transcriptomics and activity-dependent genetic labeling during awake cystometry. We used this atlas to identify neurons recruited during bladder filling and voiding, including an excitatory population restricted to the dorsal gray commissure of L6-S1, marked by expression of the neuropeptide neuromedin-S (*Nms*). *Nms*^+^ neurons receive lower urinary tract afferent and descending brainstem input, project to EUS motor neurons and to thoracolumbar sympathetic preganglionic neurons, and send ascending projections to the periaqueductal gray. Silencing them caused pervasive urinary leakage, whereas their activation promoted urine storage and recruited the EUS. Excitatory *NMS*^+^ neurons with similar molecular and anatomical features are present in the human sacral spinal cord. Together, these findings establish a molecularly defined spinal neuronal population as a key component of urinary continence and uncover the circuit architecture linking somatic and autonomic pathways essential for urine storage.

## RESULTS

### An activity-guided transcriptomic atlas of the lumbosacral spinal cord

We first used Fos^2A-iCreER^::H2B-TRAP mice to express a fluorescent nuclear label in activated neurons, thereby permanently labeling spinal neurons recruited during repeated bladder filling and voiding in awake animals (Figure 1A). TRAP-labeled neurons were mostly observed in the dorsal gray commissure (DGC), dorsal horn (DH), and intermediolateral (IML) region of the lumbosacral spinal cord (Figure 1B). To compare TRAP labeling^29^ with an established marker of neuronal activation^30^, we examined c-Fos expression following a second cystometry session in the same mice seven days later. The two approaches identified substantial overlap, particularly within the DGC, where 58% of neurons were double-labeled, compared with 38% in the lumbar 6 -sacral 1 (L6-S1) spinal cord sections overall (Figure 1C). This correspondence demonstrates the utility of the TRAP approach for permanently labeling and subsequently isolating neurons active during LUT stimulation. Along the rostro-caudal axis, TRAP labeling was most prominent in the caudal lumbar and sacral segments (Figure 1D and Figure S1), in accordance with previous studies using cFos and retrograde viral tracer approaches^3,31–33^.

**Figure 1.**
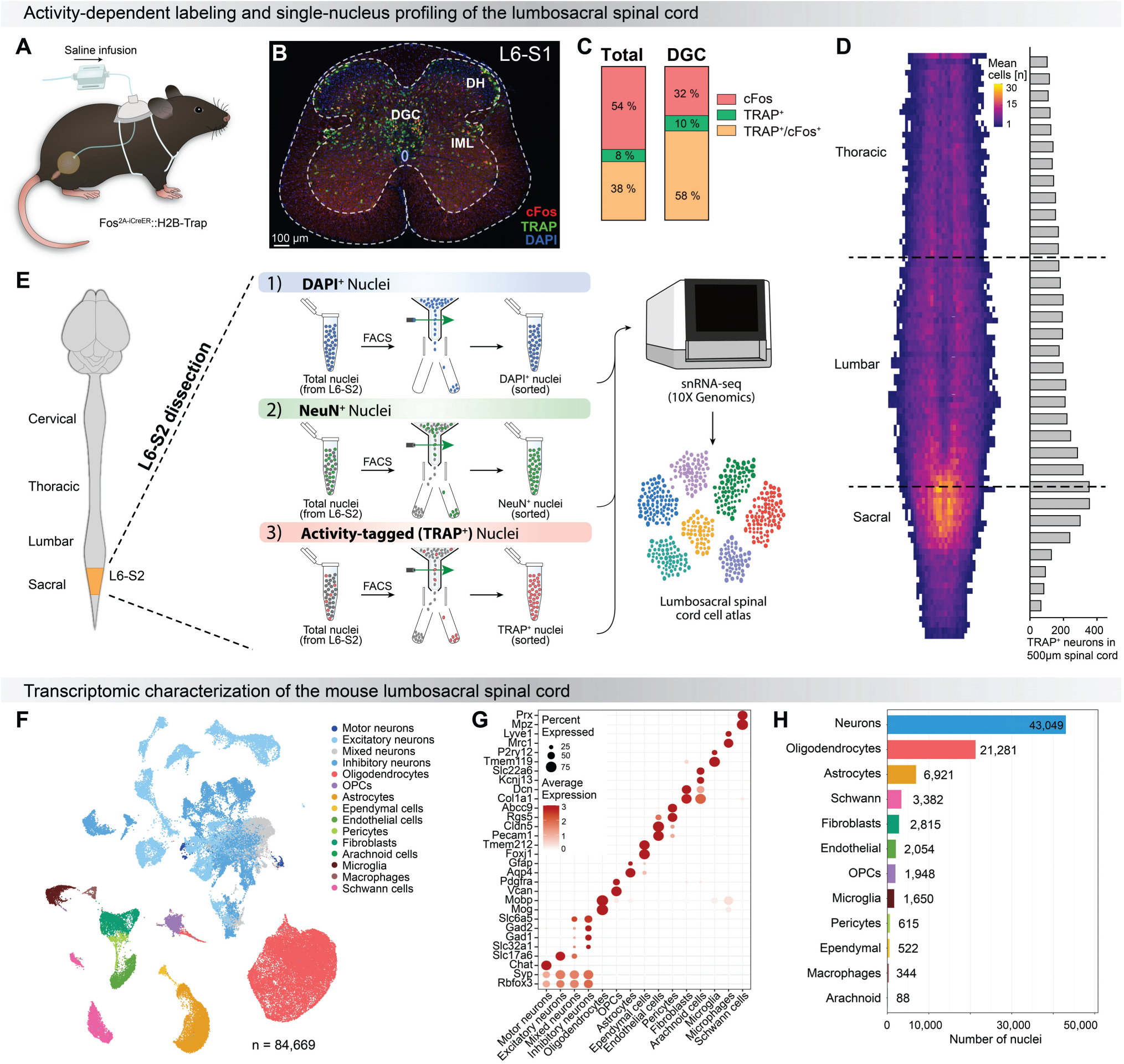
An activity-guided approach to elucidate the cellular organization of the lumbosacral spinal cord. **(A)** Schematic of activity-dependent neuronal tagging in Fos^2A’iCreER^::H2B-TRAP mice during saline bladder infusion. **(B)** Representative transverse section of the L6-S1 spinal cord showing cFos (red), TRAP-labeled neurons (green), and DAPI (blue). Dashed lines delineate the gray matter and selected anatomical regions. **(C)** Relative proportions of cFos+, TRAP+, and double cFos+/TRAP+ neurons in the whole L6-S1 section (Total) versus within the DGC, quantified in 27 sections from n = 3 mice. **(D)** Rostro-caudal distribution of TRAP+ neurons across lower thoracic, lumbar, and sacral levels, with the mean number of TRAP+ neurons quantified at 500-pm intervals along the spinal cord (n = 3 mice). **(E)** Schematic of the single-nucleus RNA-sequencing (snRNA-seq) workflow. L6-S2 spinal cord tissue was dissected, and nuclei were isolated and subjected to fluorescence-activated cell sorting (FACS) to enrich DAPI+ nuclei, NeuN+ neuronal nuclei, or TRAP+ nuclei active during stimulation of the lower urinary tract function. **(F)** UMAP representation of 84,669 nuclei from 13 sequencing samples derived from 67 mice (34 males, 33 females), colored according to major neuronal and non-neuronal cell classes. **(G)** Dot plot showing expression of canonical marker genes used to annotate the major cell classes. Dot size represents the percentage of nuclei expressing each gene and color indicates scaled average expression. **(H)** Number of nuclei assigned to each major cell class in the integrated lumbosacral spinal cord atlas. DGC, dorsal gray commissure; DH, dorsal horn; IML, intermediolateral region; L6, lumbar 6; OPCs, oligodendrocyte precursor cells; SI, sacral 1. Scale bar in B, 100 μm.

Although existing single-cell transcriptomic studies have characterized the molecular diversity of the spinal cord, much of this work has focused on lumbar or more rostral segments^22–25^. We therefore generated a molecular atlas of the L6-S2 spinal cord using single-nucleus RNA sequencing (snRNA-seq). To capture the entire cellular diversity of this region while enriching for the neuronal populations specifically recruited during bladder filling and voiding, we used three complementary nuclei isolation strategies (Figure 1E). We collected DAPI⁺ nuclei to capture both neuronal and non-neuronal cell populations (ALL), NeuN⁺ nuclei to enhance neuronal representation and achieve greater resolution of neuronal diversity, and TRAP⁺ nuclei to enrich for neurons recruited during lower urinary tract stimulation. This combined sampling strategy allowed us to identify activity-tagged neurons within the broader molecular taxonomy of the lumbosacral spinal cord. Following quality control, the resulting integrated atlas comprised 84,669 nuclei (Figure 1F and Figure S2). Expression of canonical molecular markers distinguished the major neuronal and non-neuronal cell populations (Figure 1G). Our atlas contained 43,049 neuronal nuclei, 21,281 oligodendrocytes, 6,921 astrocytes, and smaller populations of Schwann cells, oligodendrocyte precursor cells, vascular cells, and immune cells (Figure 1H).

### Molecular and spatial identity of *Nms*⁺ neurons

Building on our characterization of the lumbosacral spinal cord’s cellular composition and molecular diversity, we next examined how its constituent populations are organized anatomically. We integrated our snRNA-seq atlas with Visium HD spatial transcriptomics using RCTD-based label transfer to map transcriptionally defined cell populations to their anatomical locations within lumbosacral segments L6-S1 (Figure 2A). Sub-clustering of the non-neuronal cells identified five oligodendrocyte-lineage subtypes, three astroependymal, seven vascular-associated, two immune, and three Schwann cell populations (Figures S6-10). Among these, some oligodendrocyte and astrocyte populations were preferentially concentrated in gray matter, whereas others were predominantly distributed in the white matter. Further analysis of the neuronal subset resolved 40 subpopulations, comprising 17 excitatory, 16 inhibitory, four mixed excitatory/inhibitory, and three motor neuron populations (Figure 2B and Figures S3, S4). Spatial mapping revealed distinct anatomical distributions: somatic motor neurons localized to ventral regions, whereas several interneuron populations occupied the dorsal horn and intermediate gray matter (Figure S5). Most transcriptionally distinct neuronal populations mapped to the dorsal horn, consistent with previous atlases reporting greater transcriptional diversity among dorsal neurons than ventral neurons^22,23,28^.

**Figure 2.**
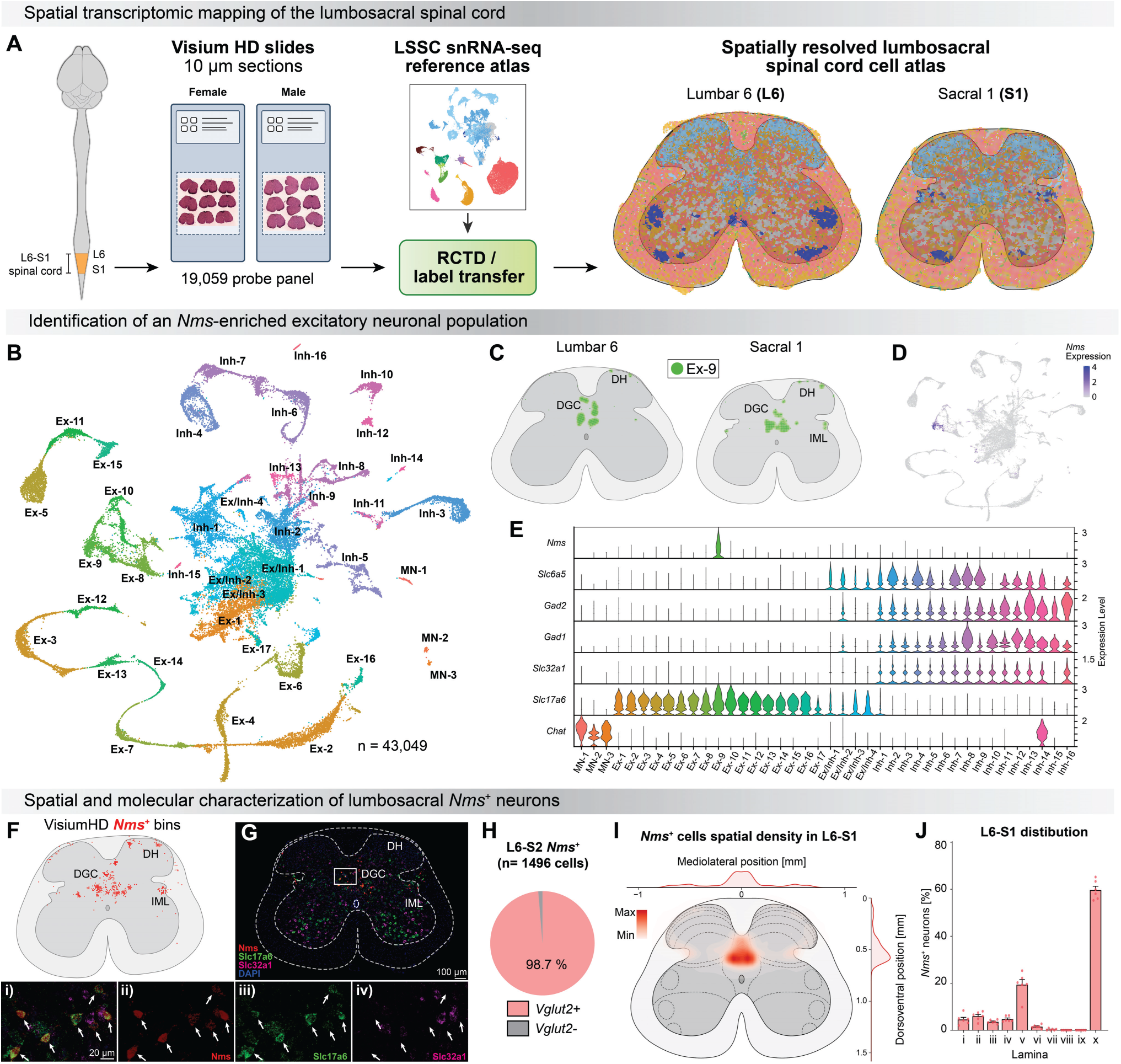
*Nms* defines a spatially restricted excitatory neuronal population in the lumbosacral spinal cord **(A)** Schematic of the Visium HD spatial transcriptomics workflow. L6-S1 spinal cord sections from n = 6 mice (3 female and 3 male; 3 sections per mouse, 18 sections total) were profiled using the mouse transcriptome probe set v2.0 (19,059 probes) and integrated with the LSSC snRNA-seq reference atlas by RCTD to generate a spatially resolved lumbosacral spinal cord cell atlas. **(B)** UMAP representation of 43,049 neuronal nuclei, colored according to neuronal subpopulation. **(C)** Spatial distribution of Visium HD bins assigned to the Ex-9 cluster in representative L6 and S1 spinal cord sections following label transfer. **(D)** UMAP feature plot showing highly restricted *Nms* expression across the neuronal atlas, predominantly localized to the Ex-9 cluster. **(E)** Violin plots showing expression of *Nms* and canonical markers of cholinergic, excitatory, and inhibitory neuronal identity across neuronal subpopulations. **(F)** Spatial distribution of Visium HD bins positive for *Nms* in the L6-S1 spinal cord. **(G)** Representative RNAscope image showing *Nms* (red), *Slcl 7a6* (green), *Slc32al* (magenta), and DAPI (blue) expression in the L6-S1 spinal cord. Enlarged images of the rectangle in g **(i-iv)** show representative *Nms^+^* neurons and their co-expression with *Slcl7a6* and *Slc32al*. **(H)** Proportion of *Nms^+^* neurons co-expressing the excitatory neuronal marker *Slcl7a6 (Vglut2)* across L6-S2 (n = 1,496 *Nms^+^* cells from n = 7 mice). **(I)** Spatial density of *Nms^+^* neurons within the L6-S1 spinal cord. Marginal density plots show the mediolateral and dorsoventral distributions of *Nms^+^* neurons. **(J)** Distribution of *Nms^+^* neurons across spinal cord laminae in L6-S1 (n = 7 mice, 3 sections per mouse). Individual points represent mice. Data are presented as mean ± SEM. DGC, dorsal gray commissure; DH, dorsal horn; IML, intermediolateral region. Scale bar in g, 100 μm. Scale bar in g (i-iv), 20 μm.

Among the excitatory populations, Ex-9 was concentrated in the DGC at both L6 and S1 (Figure 2C), a region implicated in spinal processing of bladder-related sensory information^2,3,34^. Further supporting its role in LUT control, Ex-9 was enriched among activity-tagged nuclei, as were four other excitatory and several inhibitory neuronal populations, along with cholinergic motor neurons (Figure S3F). Molecular profiling identified neuromedin-S (*Nms*) as a selective marker of Ex-9 (Figure 2D,E). Spatial transcriptomics showed that *Nms* expression was enriched in the DGC, with additional presence in the dorsal horn and intermediolateral region (Figure 2F). Multiplex fluorescent in situ hybridization confirmed the excitatory nature of *Nms*⁺ neurons, with 98.7% co-expressing *Slc17a6*, which encodes vesicular glutamate transporter 2 (*Vglut2*), and little to no overlap with the inhibitory marker *Slc32a1* (Figure 2G,H). Anatomical reconstruction revealed the highest density of *Nms*⁺ neurons in the DGC, immediately above the central canal (Figure 2I). Of the inferred *Nms*^+^ neurons, approximately 60% were located in lamina X and 20% in lamina V (Figure 2J). Consistent with the enrichment of Ex-9 among activity-tagged nuclei in the snRNAseq dataset (Figure S3F), histological analysis demonstrated that 68% of DGC-*Nms*⁺ neurons were indeed TRAP-labeled following bladder filling and voiding, compared with 25% in the dorsal horn and intermediolateral region (Figure S11A-D). Furthermore, rostro-caudal mapping revealed the *Nms*⁺ neurons to be predominantly enriched in the L6-S1 segments, with few neurons at more rostral and caudal spinal levels (Figure S11E,F).

Together, these findings identify *Nms*⁺ neurons as a molecularly distinct, glutamatergic population concentrated in the DGC of the lumbosacral spinal cord and prominently recruited during bladder filling and voiding. This molecular, anatomical, and activity-dependent evidence strongly implicates *Nms*^+^ neurons in LUT control.

### *Nms*⁺ neurons engage both spinal and supraspinal circuits involved in lower urinary tract function

After identifying *Nms*⁺ neurons as a population recruited during bladder filling and voiding, we asked how their anatomical connections position them to influence bladder and urethral sphincter control. To trace their axonal projections, we expressed Cre-dependent Synaptophysin-tdTomato in L6-S1 *Nms*⁺ neurons (Figure 3A). In the lumbosacral spinal cord, synaptophysin-labeled boutons were closely apposed to ChAT⁺ EUS motor neurons in the dorsolateral nucleus, Onuf’s nucleus in humans, that were identified by retrograde labeling from the EUS with Cholera toxin subunit B (Figure 3B). Notably, synaptophysin-labeled boutons were not detected in close apposition to neighboring ChAT⁺ motor neurons that lacked retrograde labeling from the EUS, suggesting preferential targeting of motor neurons within this nucleus. *Nms*⁺ neurons also projected rostrally to the IML of T13, which contains sympathetic preganglionic neurons involved in urine storage^2,35,36^. In this region, labeled boutons were in close proximity to ChAT⁺ neurons (Figure 3C). These anatomical relationships position *Nms*⁺ neurons to influence both somatic sphincter and sympathetic bladder pathways associated with urinary storage. In addition to their spinal projections, *Nms*⁺ neurons projected to supraspinal regions involved in micturition control, including Barrington’s nucleus, the lateral and ventrolateral periaqueductal gray (PAG)^37,38^, and the lateral parabrachial nucleus (PBN)^37–43^ (Figure 3D-F). Projections were also observed in the rostral ventrolateral medulla, midbrain reticular and pretectal regions, and thalamus (Figure S11G-I).

**Figure 3.**
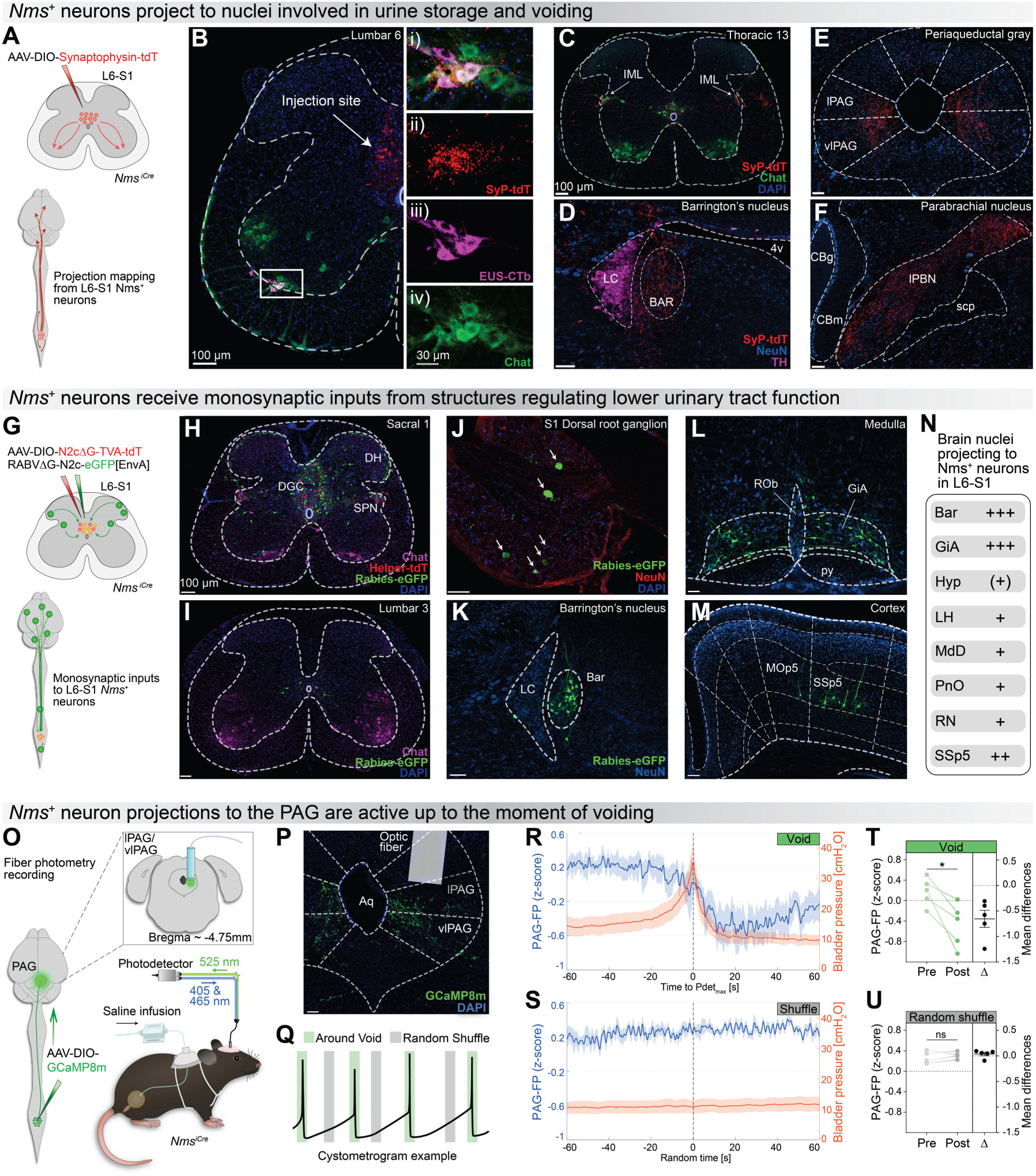
*Nms^+^* lumbosacral neurons engage central circuits regulating lower urinary tract function. **(A)** Schematic of axonal projections from L6-S1 *Nms^+^* neurons. **(B)** Representative L6 injection site. Boxed region is enlarged in **i-iv,** showing SyP-tdT+ boutons in close apposition to ChAT^+^ neurons and retrogradely labeled EUS motor neurons (EUS-CTb). **(C-F)** SyP-tdT-labeled projections to the T13 intermediolateral cell column region **(C),** Barrington’s nucleus **(D),** lateral/ventrolateral periaqueductal gray **(E),** and lateral parabrachial nucleus **(F).** Anterograde projection tracing was performed in n = 4 mice. **(G)** Schematic of monosynaptic retrograde tracing from L6-S1 *Nms^+^* neurons. **(H-M)** Representative rabies-labeled neurons at the S1 injection site **(H),** L3 spinal cord **(I),** S1 dorsal root ganglion **(J),** Barrington’s nucleus **(K),** medulla **(L),** and cortex **(M).** Monosynaptic retrograde tracing was performed in n = 4 mice. (N) Summary of brain regions that directly innervate L6-S1 *Nms^+^* neurons. +++ indicates abundant input cells, and (+) sparse input cells. **(O)** Schematic of fiber-photometry recordings from *Nms^+^* projections in the lateral/ventrolateral PAG during bladder filling and voiding. **(P)** Representative optic-fiber placement and GCaMP8m-labeled *Nms^+^* terminals in the PAG. **(Q)** Schematic of event-aligned analysis around voids and randomly shuffled non-voiding time points. **(R)** Mean PAG *Nms^+^* terminal fluorescence and bladder pressure aligned to the void-associated bladder-pressure peak (Pdetmax; ±60 s; n = 5 mice). (S) Corresponding signals aligned to randomly shuffled non-voiding time points from the same animals (n = 5 mice). **(T)** Paired comparison of mean PAG fluorescence before and after void-associated bladder-pressure peaks (n = 5 mice; two-tailed paired Student’s t-test, t = 3.961, df= 4, P = 0.01677. **(U)** Paired comparison of mean PAG fluorescence before and after randomly selected time points (n = 5 mice; two-tailed paired Student’s t-test, t = 1.126, df = 4, P = 0.3231. In **(R)** and (S), solid lines represent the mean, and shaded areas indicate SEM. In **(T)** and **(U),** individual points represent mice, with paired measurements connected by lines. Data are presented as mean ± SEM. *p < 0.05; ns, not significant. 4v, fourth ventricle; Aq, cerebral aqueduct; Bar, Barrington’s nucleus; CBg, granular layer of the cerebellar cortex; CBm, molecular layer of the cerebellar cortex; DGC, dorsal gray commissure; DH, dorsal horn; EUS, external urethral sphincter; GiA, gigantocellular reticular nucleus; Hyp, hypothalamus; IML, intermediolateral region; LC, locus coeruleus; LH, lateral hypothalamic area; lPAG, lateral periaqueductal gray; lPBN, lateral parabrachial nucleus; MdD, medullary reticular nucleus; MOp5, Primary motor area layer 5; Nms, Neuromedin-S; PAG, periaqueductal gray; PnO, pontine reticular nucleus oral part; py, pyramidal tract; RN, red nucleus; ROb, Raphe obscurus nucleus; scp, superior cerebellar peduncle; SPN, sacral parasympathetic nucleus. SSp5, primary somatosensory area layer 5; vlPAG, ventrolateral periaqueductal gray. Scale bars, 100 μm; bB, i-iv, 30 μm.

To identify the neuronal populations that provide input to *Nms*⁺ neurons, we performed Cre-dependent monosynaptic rabies tracing (Figure 3G). Rabies-labeled neurons were distributed locally throughout the DGC, DH, and IML regions of the lumbosacral spinal cord (Figure 3H). In more rostral lumbar segments, labeled neurons were concentrated just lateral to the central canal (Figure 3I), near the reported location of interneurons implicated in EUS bursting during voiding^31,34,44,45^. Additional labeling was observed in the sacral dorsal root ganglia (DRGs), whose primary sensory neurons convey afferent information from peripheral organs such as the bladder (Figure 3J)^46^. Among supraspinal regions, prominent labeling was found in Barrington’s nucleus, the gigantocellular reticular formation, and the somatosensory cortex (Figure 3K-N), with sparser labeling in the hypothalamus, red nucleus, and other pontine and medullary reticular regions (Figure S11J-O). Remarkably, the combined anterograde and retrograde tracing experiments revealed bidirectional connectivity between the lumbosacral *Nms*⁺ neuronal population and Barrington’s nucleus. Together, these findings show that *Nms*⁺ neurons receive peripheral sensory and descending supraspinal inputs while projecting to spinal regions involved in somatic sphincter and sympathetic bladder control, as well as to supraspinal centers regulating micturition. This organization provides the neural circuit architecture for *Nms*⁺ neurons to integrate these signals and influence the coordinated activity of the bladder and urethral sphincter required for urinary continence.

### PAG-projecting *Nms*⁺ neurons exhibit voiding-associated changes in activity

Projections from lumbosacral *Nms*⁺ neurons to the PAG are of particular interest because the PAG integrates ascending bladder-filling information with signals from higher brain centers to regulate the transition between urine storage and voiding^1,47^. We therefore investigated the activity of this ascending pathway during bladder filling and voiding. DIO-GCaMP8m was expressed in L6-S1 *Nms*⁺ neurons, and calcium signals from their axon terminals in the caudal lateral and ventrolateral PAG were recorded by fiber photometry during awake cystometry (Figure 3O-Q). *Nms*⁺ neuron activity began to decrease before peak bladder pressure, reached its lowest level shortly after the pressure peak associated with voiding, and remained reduced during early filling (Figure 3R,T). No comparable change was observed when fluorescence signals were aligned to randomly selected time points during bladder storage (Figure 3S,U). These findings reveal a voiding-associated reduction in Nms⁺ terminal activity within the PAG, suggesting that ascending signaling from spinal *Nms*^+^ neurons is dynamically regulated during the transition from urine storage to voiding.

### Silencing *Nms*⁺ neurons causes urinary **incontinence**

The anatomical projections of *Nms*⁺ neurons to the dorsolateral nucleus, which contains EUS motor neurons, and to the lower thoracic IML suggest that these neurons contribute to both somatic and sympathetic mechanisms of urine storage. We expressed Cre-dependent tetanus toxin light chain (DIO-TeTxLC) in L6-S1 *Nms*⁺ neurons to test whether synaptic output from these lumbosacral neurons is required for urinary continence (Figure 4A,B). Urinary function was assessed longitudinally using micturition video thermography in freely behaving mice (Figure 4C). Before TeTxLC injection, mice exhibited voluntary, large-volume voids concentrated in the corners of the recording chamber. After TeTxLC-mediated silencing, they developed urinary incontinence with frequent, small-volume leakage events distributed throughout the chamber and persisting throughout the run (Figure 4D-G). Three weeks after injection, mice showed fewer intentional voids, lower average void volume, and substantially increased leakage (Figure 4H-J). These changes developed progressively, with fewer voids in the first week, increased leaks by the second week, and a significant reduction in void volume by the third week (Figure S12A-C). Thus, synaptic output from lumbosacral *Nms*⁺ neurons is essential for maintaining urinary continence and preventing leakage during bladder filling.

**Figure 4.**
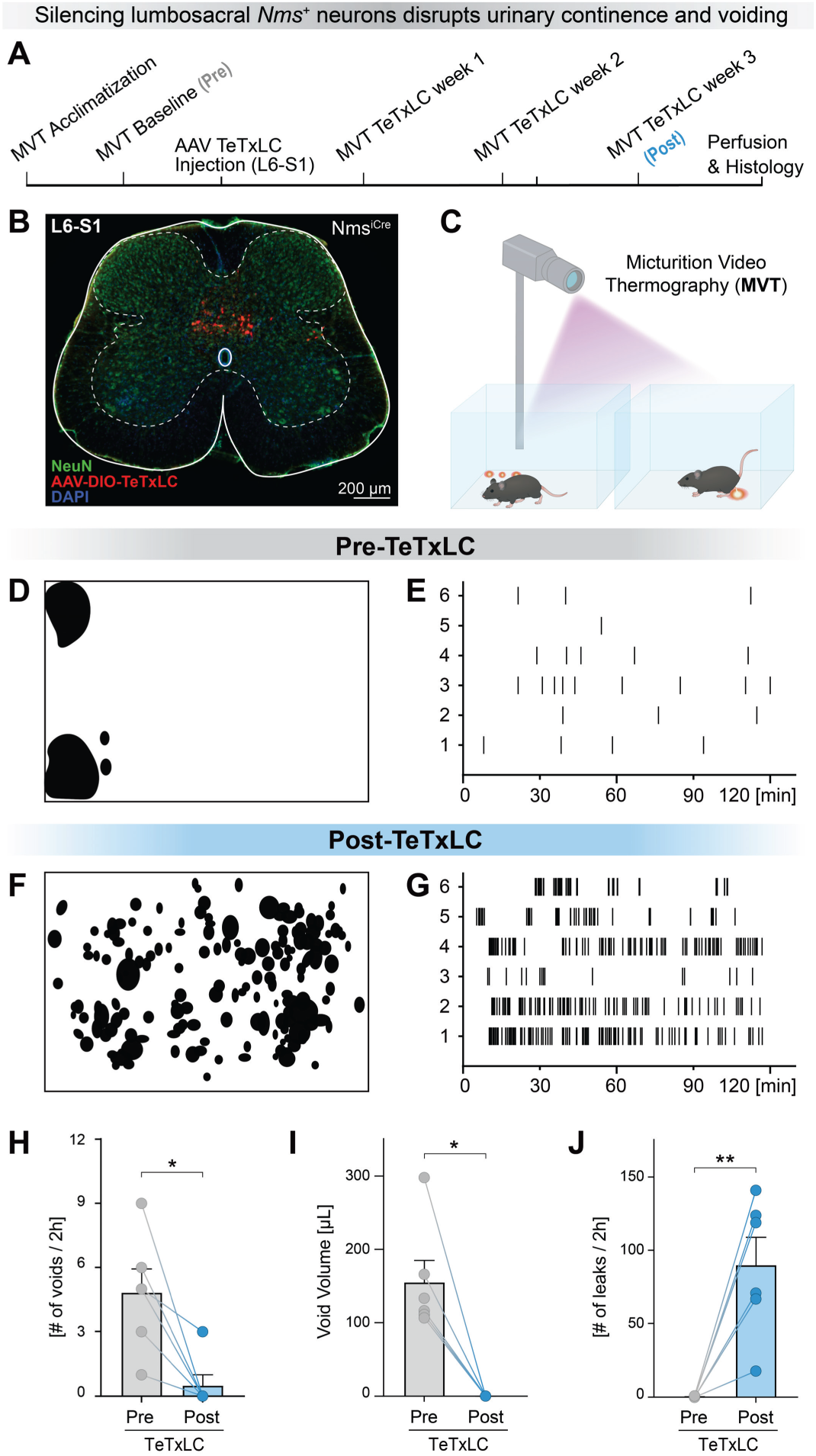
Silencing lumbosacral *Nms^+^* neurons disrupts urinary continence and voiding. **(A)** Experimental timeline for chronic silencing of L6-S1 *Nms^+^* neurons and longitudinal assessment of urinary function by micturition video thermography (MVT). **(B)** Representative L6-S1 spinal cord section showing TeTxLC expression in *Nms^+^* neurons. NeuN, green; TeTxLC, red; DAPI, blue. **(C)** Schematic of the MVT assay used to quantify urinary events in freely behaving mice. **(D and F)** Representative spatial distribution of urinary events before **(D)** and after **(F)** TeTxLC-mediated silencing. Circle size indicates the volume of individual urinary events. **(E and G)** Raster plots showing the frequency of urinary events during 2-h MVT recordings before **(E)** and after **(G)** TeTxLC-mediated silencing. Each row represents one mouse and each vertical line one urinary event. **(H)** Number of voids before and three weeks after TeTxLC-mediated silencing (n = 6 mice, 4 male and 2 female; two-tailed paired Student’s t-test, t = 3.606, df= 5, P = 0.0155). **(I)** Average void volume before and after silencing (n = 5 mice following exclusion of one data point by ROUT outlier analysis, **Q =** 1%; two-tailed paired Student’s t-test, t = 4.410, df = 4, P = 0.0116). **(J)** Number of urinary leaks before and after silencing (n = 6 mice, 4 male and 2 female; two-tailed paired Student’s t-test, t = 4.786, df = 5, P = 0.0049). In **(H-J),** individual points represent mice, with lines connecting paired measurements. Bars show mean ± SEM. *p < 0.05, **p < 0.01. Scale bar, 200 μm **(B).**

### Nms⁺ neurons gate urine storage

Because silencing lumbosacral *Nms*⁺ neurons caused urinary incontinence, we next tested whether activating them promotes urine storage. We expressed DIO-hM3Dq in L6-S1 *Nms*⁺ neurons, whose labeled processes extended towards the dorsolateral motor nuclei containing EUS motor neurons (Figure 5B). Using micturition video thermography (Figure 5A), we found that chemogenetic activation with deschloroclozapine (DCZ) significantly increased latency to the first void and reduced voiding frequency, without significantly affecting the average volume per void (Figure 5C-E). We next examined the effects of *Nms*⁺ neuron activation on bladder and urethral function using simultaneous cystometry and EUS electromyography (EUS-EMG; Figure 5F-H). Upon DCZ administration, peak bladder pressure significantly increased without affecting minimum pressure or inter-contraction interval (Figure 5I-K). *Nms*^+^ neurons activation also markedly enhanced EUS-EMG activity (Figure 5L), consistent with their anatomical projections to EUS motor neurons.

**Figure 5.**
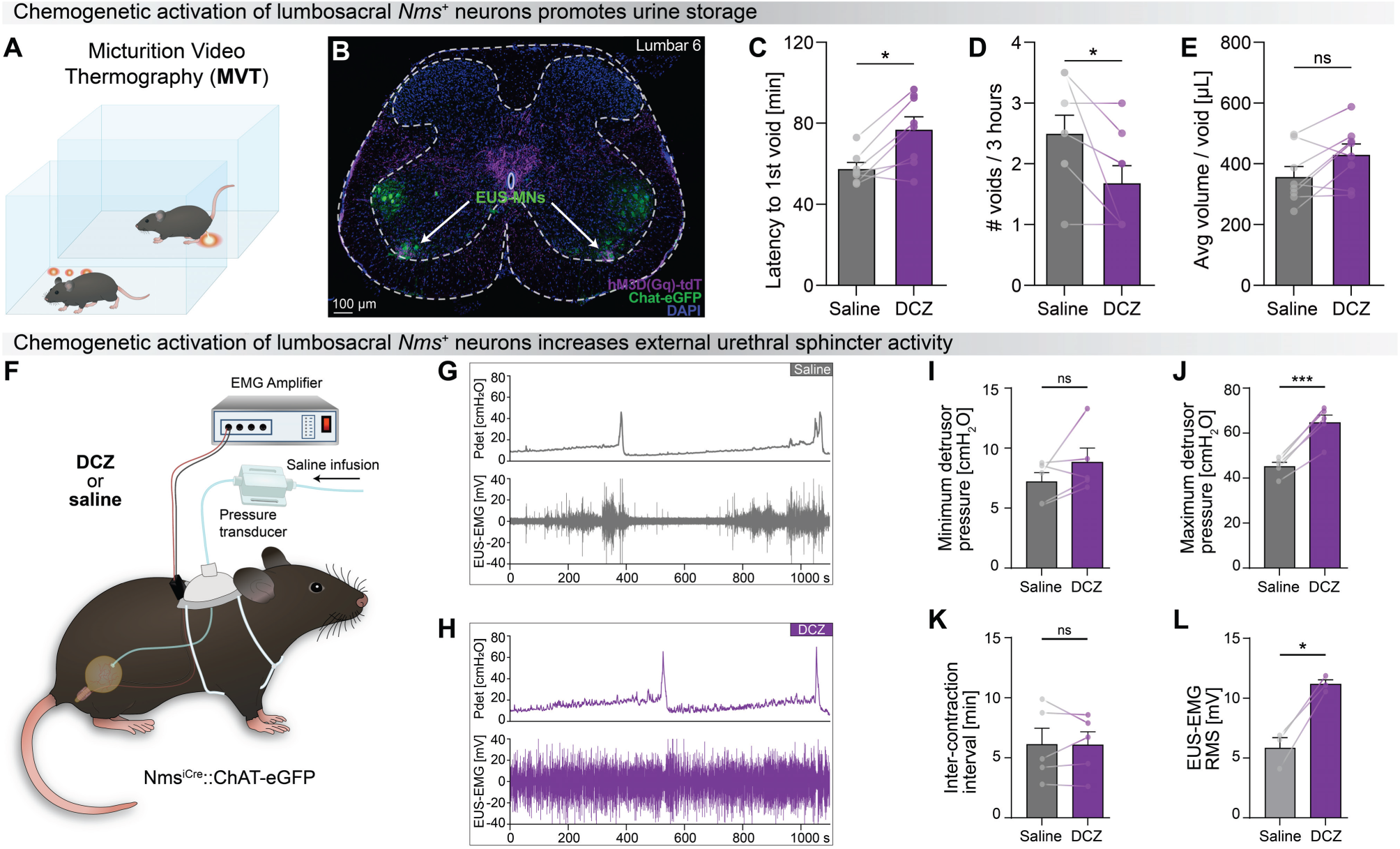
Chemogenetic activation of lumbosacral *Nms^+^* neurons promotes urine storage and increases external urethral sphincter activity. **(A)** Schematic of micturition video thermography (MVT). For MVT, saline and Deschloroclozapine (DCZ; 0.5 mg/kg) conditions were alternated across four 3-h sessions (two per condition), with measurements averaged within each animal (n = 8 mice, 4 males and 4 females). **(B)** Representative L6 spinal cord section showing hM3Dq-expressing *Nms^+^* neurons and their processes extending toward ChAT-eGFP-labeled EUS motor neurons in the dorsolateral nucleus (white arrows). hM3Dq reporter, magenta; ChAT-eGFP, green; DAPI, blue. **(C)** Latency to first void (n = 7 mice after exclusion of one value by ROUT outlier analysis, **Q =** 1%; two-tailed paired Student’s t-test, t = 3.589, df = 6, P = 0.0115). **(D)** Number of voids over 3 h following saline or DCZ administration (n = 8 mice; two-tailed paired Student’s t-test, t = 2.876, df = 7, P = 0.0238). **(E)** Average volume per void (n = 8 mice; two-tailed paired Student’s t-test, t = 2.317, df = 7, P = 0.0536). **(F)** Schematic of simultaneous cystometry and external urethral sphincter electromyography (EUS-EMG). (G **and H)** Representative detrusor pressure and EUS-EMG recordings following saline (G) or DCZ **(H)** administration. **(I)** Minimum detrusor pressure (n = 5 mice, 3 males and 2 females; two-tailed paired Student’s t-test, t = 1.529, df = 4, P = 0.2010). **(J)** Maximum detrusor pressure (n = 5 mice; two-tailed paired Student’s t-test, t = 10.14, df = 4, P = 0.0005). **(K)** Inter-contraction interval (n = 5 mice; two-tailed paired Student’s t-test, t = 0.07551, df = 4, P = 0.9434). **(L)** EUS-EMG root mean square (RMS) amplitude (n = 3 male mice; two-tailed paired Student’s t-test, t = 8.243, df = 2, P = 0.0144). In **(C-E)** and **(I-L),** individual points represent mice, lines connect paired measurements, and bars show mean ± SEM. *p < 0.05, ***p < 0.001; ns, not significant. Scale bar, 100 μm (B).

The pronounced increase in sphincter activity prompted us to investigate whether *Nms*^+^ neurons could rapidly recruit the EUS. We expressed DIO-ChrimsonR in L6-S1 *Nms*⁺ neurons and optogenetically stimulated them during concomitant bladder pressure and EUS-EMG recordings in urethane-anesthetized mice (Figure 6A-C). Photostimulation with 620-nm light rapidly evoked robust EUS responses, whereas 465-nm control light elicited none (Figure 6D-G). EUS recruitment increased with stimulation frequency, with significant responses at 10 and 20 Hz (Figure. 6H). Individual light pulses elicited discrete EUS activity bouts at lower frequencies, whereas higher frequencies produced increasingly tonic sphincter activity (Figure S13A-E). *Nms*^+^ neuron activation also produced small, delayed changes in bladder pressure, most prominently at 20 Hz, although smaller pressure deflections were observed during control illumination (Figure 6I,J). The rapid recruitment of the EUS before changes in bladder pressure suggests that sphincter activation was not secondary to increased bladder pressure. Together with the urinary incontinence caused by silencing *Nms*⁺ neurons, these findings establish this molecularly defined lumbosacral population as a critical component of the spinal circuitry supporting urinary continence. *Nms*^+^ neuron activation promotes urine storage and rapidly recruits the EUS, functionally linking this population to the somatic motor output required to maintain urethral closure during bladder filling.

**Figure 6.**
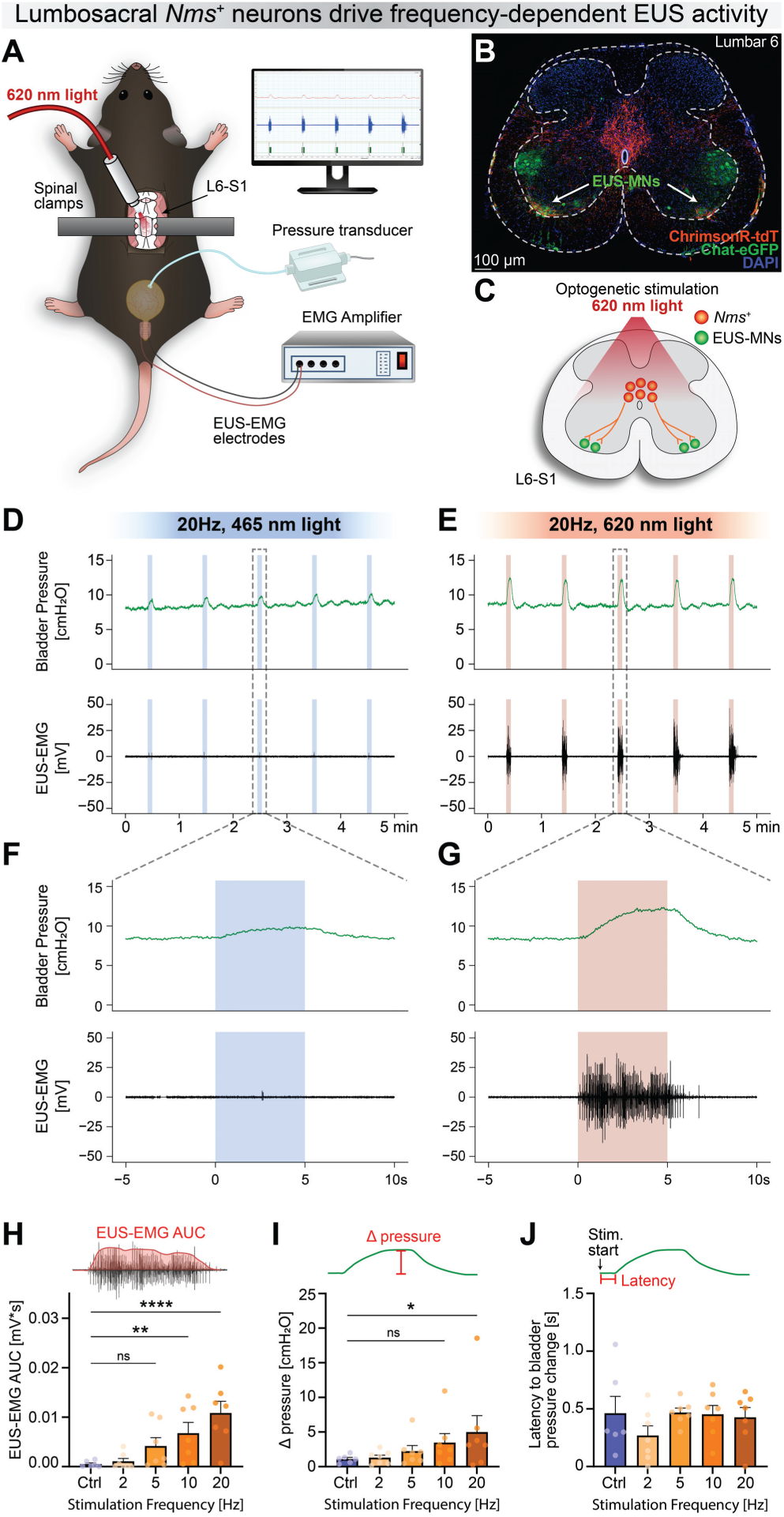
Optogenetic activation of lumbosacral *Nms^+^* neurons rapidly recruits external urethral sphincter activity and increases bladder pressure. **(A)** Schematic of acute optogenetic stimulation of L6-S1 *Nms^+^* neurons during simultaneous bladder pressure and external urethral sphincter electromyography (EUS-EMG) recordings under urethane anesthesia. **(B)** Representative L6 spinal cord section showing ChrimsonR-tdTomato-labeled *Nms^+^* neurons and processes surrounding the dorsolateral nucleus containing ChAT-eGFP-labeled EUS motor neurons (EUS-MNs). ChrimsonR-tdTomato, red; ChAT-eGFP, green; DAPI, blue. **(C)** Schematic illustrating optogenetic stimulation of Nms^+^ neurons and their anatomical relationship with EUS-MNs. **(D and E)** Representative bladder pressure and EUS-EMG recordings during 20-Hz stimulation with 465-nm control light **(D)** or 620-nm light **(E).(F and G)** Expanded traces showing bladder pressure and EUS-EMG responses to control **(F)** or 620-nm (G) stimulation. Shaded regions indicate light stimulation. **(H-J)** Quantification across n = 7 male mice, except for the control condition (n = 6). **(H)** EUS-EMG area under the curve (AUC; repeated-measures mixed-effects model, F(4, 23) = 13.70, P < 0.0001; Dunnett-adjusted p values versus control at 2, 5, 10, and 20 Hz: 0.9297, 0.0788, 0.0025, and <0.0001, respectively). **(I)** Stimulation-evoked change in bladder pressure (repeated-measures mixed-effects model, F(4, 23) = 3.414, P = 0.0248; Dunnett-adjusted P values versus control at 2, 5, 10, and 20 Hz: 0.9841, 0.6358, 0.1641, and 0.0149, respectively). **(J)** Latency to bladder pressure response (repeated-measures mixed-effects model, F(4, 23) = 1.306, P = 0.2974; Dunnett-adjusted P values versus control at 2, 5, 10, and 20 Hz: 0.3729, 0.9808, 0.9963, and >0.9999, respectively). In **(H-J),** individual points represent mice, and bars show mean ± SEM. *p < 0.05, **p < 0.01, ****p < 0.0001; ns, not significant. Scale bar, 100 μm (B).

### Conservation of *NMS*-expressing neurons in the human spinal cord

Given the critical role of lumbosacral *Nms*⁺ neurons in maintaining urinary continence in mice, we asked whether a corresponding neuronal population exists in the human spinal cord. We first interrogated a publicly available snRNA-seq dataset by Yadav and colleagues of the adult human spinal cord comprising 3,153 neuronal nuclei from seven donors^28^. *NMS* was expressed across several neuronal populations, predominantly in glutamatergic neurons of the intermediate and ventral spinal cord (Figure 7A). To determine whether these populations share broader transcriptional features with their mouse counterparts, we performed a cross-species comparison of excitatory neuronal populations based on the expression of orthologous genes. The mouse *Nms^+^* neurons (Ex-9) most closely resembled two human intermediate excitatory populations, Ex-M-2 and Ex-M-3, with the latter showing prominent *NMS* expression (Figure 7A,B). To examine the spatial distribution of *NMS*-expressing neurons in the human spinal cord, we analyzed the associated spatial transcriptomic data from the L5/S1 region^28^. Spatial mapping revealed *NMS* expression within the dorsal horn and intermediate gray matter, including regions surrounding the central canal and the sacral parasympathetic nucleus (Figure 7C), broadly resembling its distribution in the mouse lumbosacral spinal cord. Next, we sought to validate these observations in human sacral spinal cord tissue (S2-S3) obtained from two donors (Figure 7D). Consistent with our observations in mice, we identified neurons co-expressing *NMS* and the glutamatergic marker *SLC17A6* in the vicinity of the central canal (Figures 7E-7G). *NMS*⁺ glutamatergic neurons were also detected dorsal to the sacral parasympathetic nucleus, in close proximity to *CHAT*-expressing neurons (Figures 7H-7K). Together, these findings support the conservation of key molecular and anatomical features of lumbosacral *Nms*⁺ neurons across mice and humans.

**Figure 7.**
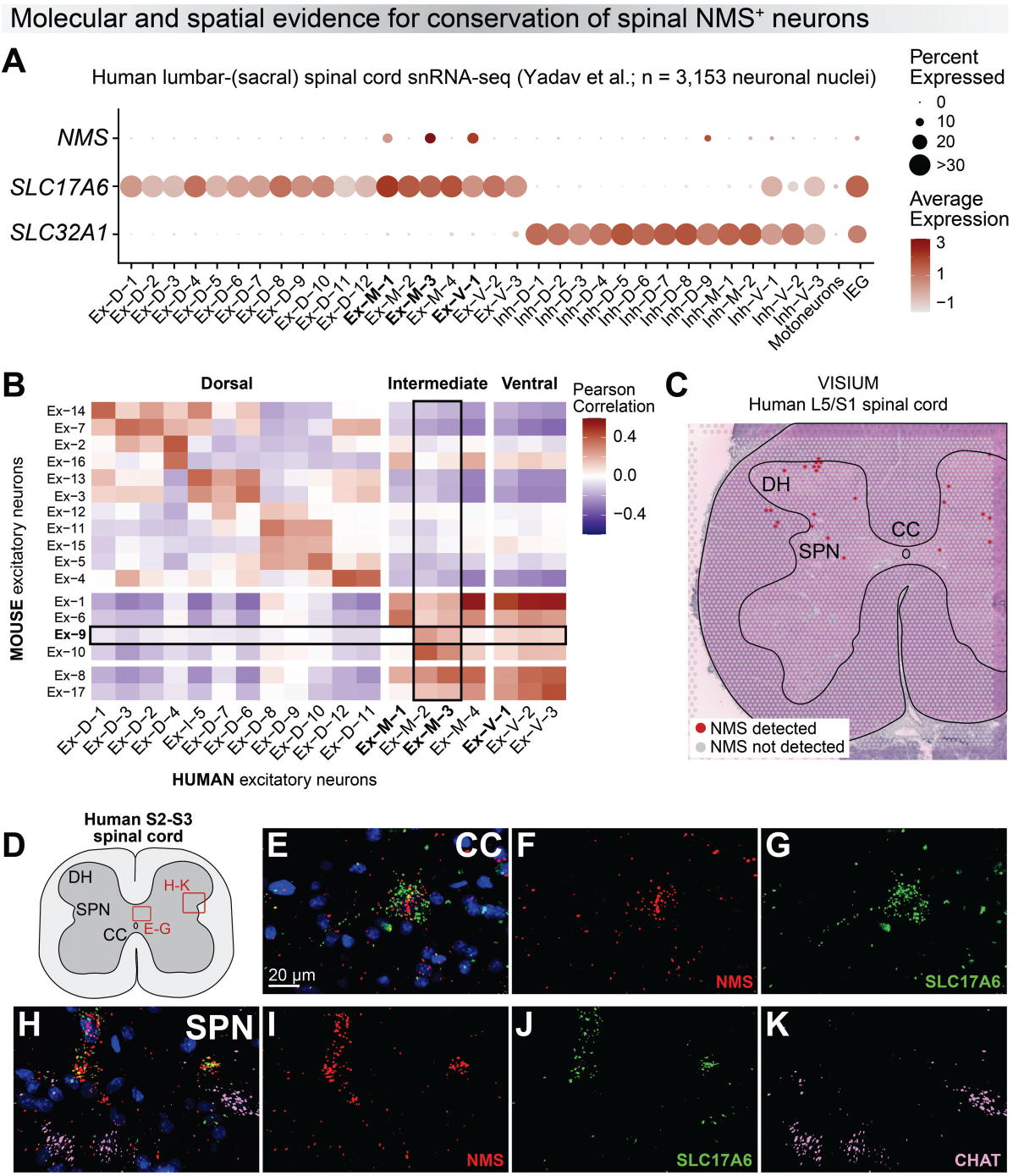
Molecular and anatomical conservation of NMS-expressing spinal neurons in humans. (A) Dot plot showing the expression of NMS, SLC17A6, and SLC32A1 across 35 neuronal populations identified in a published single-nucleus RNA-sequencing dataset of the adult human lumbar-(sacral) spinal cord (Yadav et al.; 3,153 neuronal nuclei from seven donors). Dot size indicates the percentage of nuclei expressing each gene, and color intensity represents scaled average expression. **(B)** Cross-species transcriptomic comparison of mouse lumbosacral and human lumbar-(sacral) excitatory neuronal populations based on gene-centered Pearson correlations of shared orthologous genes. Mouse neuronal populations are grouped according to their best-matching human anatomical group. Black outlines highlight the mouse *Nms^+^* population (Ex-9) and the two human intermediate excitatory neuronal populations (Ex-M-2 and Ex-M-3) exhibiting the highest transcriptional similarity to Ex-9. **(C)** Representative spatial transcriptomic map of the human L5/S1 spinal cord (lOx Genomics Visium; Yadav et al.) showing the spatial distribution of spots with detectable NMS transcripts (red). Spots without detectable NMS transcripts are shown in gray. **(D)** Schematic of the human S2-S3 spinal cord indicating the regions examined by RNAscope. **(E-G)** Representative RNAscope images showing NMS (red) and SLC17A6 (green) co-expression in neurons near the central canal (CC). **(H-K)** Representative RNAscope images showing NMS (red), SLC17A6 (green) and CHAT (magenta) expression in the region of the sacral parasympathetic nucleus (SPN). Nuclei are counterstained with DAPI (blue). Human RNAscope experiments were performed on sacral spinal cord tissue from two donors. DH, dorsal horn; SPN, sacral parasympathetic nucleus; CC, central canal. Scale bar in E-K, 20 μm.

## DISCUSSION

Urinary continence is an actively maintained physiological state that requires coordinated neural control of the lower urinary tract during bladder filling and a precisely timed switch to voiding^1,2,48^. As the bladder fills, spinal circuits adjust to urethral resistance to accommodate increasing bladder volume while remaining responsive to supraspinal signals for initiating voiding^5,6,49,50^. Although the physiological properties of these reflexes have been extensively characterized, their underlying cellular architecture remains poorly understood^34,51,52^. We identified a population of glutamatergic neurons expressing *Nms* in the lumbosacral spinal cord that is critical for maintaining urinary continence. The connectivity of these neurons suggests a broader integrative role beyond the recruitment of the urethral sphincter, linking peripheral sensory information with spinal somatic and autonomic pathways, and with supraspinal centers involved in micturition. Our work thus reveals a roadmap by which the body and central nervous system work in concert to maintain proper physiological control over bodily functions.

### Spinal circuitry maintaining urinary continence

During bladder filling, somatic motor neurons drive contraction of the external urethral sphincter (EUS), while sympathetic outflow promotes bladder relaxation and increases outlet resistance^5,35,53,54^. These functions have traditionally been attributed to distinct spinal reflex pathways^2,55^. Our tracing studies revealed that lumbosacral *Nms*⁺ neurons project to both EUS motor neurons in the dorsolateral nucleus (also known as Onuf’s nucleus in humans) and cholinergic preganglionic neurons in the lower thoracic intermediolateral column. This organization suggests a common excitatory premotor mechanism for coordinating somatic and autonomic components of urinary continence ^4,32^. A similar intersegmental organization has been described for lumbar V3 interneurons, which provide excitatory input to thoracic sympathetic preganglionic neurons, linking locomotor and autonomic spinal circuits^56^. Interestingly, epidural stimulation of the lower thoracic and lumbosacral spinal cord has been shown to prolong urine storage in rats^57,58^, raising the possibility that spinal circuits engaged by neuromodulation overlap with those identified here. Within the dorsolateral nucleus, *Nms*⁺ terminals preferentially apposed retrogradely labeled EUS motor neurons, but were notably absent from neighboring CTb-negative motor neurons. This suggests selective targeting of the urethral sphincter motor pool within a nucleus that also innervates several other perineal muscles^4,59^. Furthermore, rapid and frequency-dependent recruitment of EUS activity during our optogenetic stimulation is consistent with the progressive recruitment of the urethral sphincter during the guarding reflex^5,6,49,60,61^. *Nms*⁺ neurons are also innervated from the upper lumbar spinal cord, a region implicated in driving EUS bursting activity^34,44,62^. Together, these findings identify a cellular substrate through which increasing sensory input during bladder filling can be translated into increased urethral resistance. The leakage that followed silencing is unlikely to reflect overflow from a distended bladder. Overflow requires a competent outlet for the bladder to reach capacity and would emerge only after a filling delay. By contrast, leakage began immediately after placing the animals into the experimental setup. The loss of intentional voids likely reflects continuous leakage, which prevents bladder volume to reach the necessary threshold to trigger a void. Thus, silencing *Nms*^+^ neurons reduces the outlet resistance required for the bladder to fill, rather than impairing bladder emptying.

Previous studies of spinal control of the urethral sphincter have largely focused on inhibitory interneurons in the dorsal gray commissure (DGC) that facilitate sphincter relaxation during voiding, including those recruited by descending projections from Barrington’s nucleus^12–14,42,63–65^. Consistent with this inhibitory control, our complementary tracing experiments revealed projections from lumbosacral *Vgat*⁺ neurons to cholinergic motor neurons within the dorsolateral nucleus (Figure S14), but no projections to the brain. Our findings identify a complementary excitatory mechanism of EUS control that, in contrast to these inhibitory pathways, maintains urethral closure during urine storage. The sacral spinal cord contains a diverse array of neuronal populations that likely contribute to distinct aspects of pelvic organ function. While *Trpc4* expression defines a heterogeneous group of excitatory and inhibitory neurons recently implicated in bladder control and visceral pain^66^, *Nms* expression is largely restricted to a single excitatory neuronal population. The *Nms^+^* and *Trpc4^+^* populations also appear to differ in their anatomical connectivity, as *Trpc4*⁺ neurons reportedly lack projections to the brain. Whether these populations partially overlap and how they interact with local inhibitory circuits remain open questions. The molecular diversity of inhibitory neurons revealed by our atlas provides an opportunity to investigate how distinct spinal populations are recruited to alternate between urine storage and coordinated voiding.

### Integration of spinal and supraspinal control

The connectivity of *Nms⁺* neurons positions them as a bidirectional interface between spinal continence circuitry and higher-order control of micturition. In addition to their spinal projections, *Nms*⁺ neurons innervate the periaqueductal gray (PAG) and Barrington’s nucleus, key components of the micturition network, as well as the parabrachial nucleus and rostral ventrolateral medulla^37,38,40,47,67,68^. These ascending projections raise the possibility that supraspinal centers receive information not only about bladder filling but also about the engagement of spinal circuits maintaining continence. Consistent with this hypothesis, calcium signaling in *Nms*⁺ axonal terminals in the PAG declined around void-associated peak bladder pressure. Whether this reduction contributes to the initiation of voiding or reflects the disengagement of spinal continence circuitry remains unknown.

Continence, however, depends on more than spinal sensory reflexes. In humans, cortical networks contribute to voluntary bladder control^1,39^. Similarly in mice, the timing and location of micturition are influenced by social context^43^. The convergence of primary sensory afferents and inputs from the brain onto *Nms*⁺ neurons, including inputs from the primary somatosensory cortex, provides an anatomical substrate through which supraspinal centers adjust spinal continence reflexes according to behavioral demands. Several brainstem regions providing input to *Nms*⁺ neurons contain populations implicated in nociceptive modulation, including *Crh*⁺ neurons in Barrington’s nucleus^69^ and ventromedial medullary neurons that attenuate bladder hypersensitivity through projections to spinal *Trpc4*⁺ neurons^66^. Whether these pain-modulating pathways also recruit *Nms*⁺ neurons might explain the interactions between visceral pain and disturbances in lower urinary tract function^20,21^.

### Molecular organization of spinal circuits controlling pelvic functions

Although Nms identifies a population of neurons critical for continence, the contribution of neuromedin-S signaling to spinal control of the lower urinary tract remains unknown. Centrally administered neuromedin-S exerts antidiuretic effects through vasopressin release^70,71^. Nevertheless, the recruitment of EUS activity during controlled intravesical saline infusion demonstrated influences of *Nms* neuronal activation on lower urinary tract function beyond potential effects on urine production. Within our atlas, expression of neuromedin-U receptor2 (*Nmur2*), to which Nms preferentially binds, was predominantly associated with two excitatory populations (Ex-3 and Ex-12) located primarily in the dorsal horn. This suggests a possible role for neuromedin-S in modulating spinal sensory processing, including pain^19,72^. Furthermore, given the involvement of hypothalamic *Nms*⁺ neurons in circadian regulation^73,74^ and the circadian variation in bladder capacity^75^, neuromedin-S signaling may also contribute to the temporal regulation of lower urinary tract function.

The caudal lumbosacral spinal cord contains tightly intermingled neuronal circuits controlling urinary, bowel, and sexual functions^15–17^. Despite the profound impact of idiopathic and neurogenic pelvic organ dysfunction on quality of life^76–78^, relatively little is known about their cellular basis. Our approach, combining activity-dependent labeling with a spatially resolved transcriptomic atlas, can be extended to other physiological processes, including defecation and sexual behavior, to identify neuronal populations that may otherwise be challenging to distinguish anatomically^17,79^.

Importantly, the identification of transcriptionally similar neuronal populations in humans, and the presence of *NMS*⁺ glutamatergic neurons in corresponding anatomical regions of the human sacral spinal cord support conservation of key molecular and spatial features of this population. These findings are particularly relevant given the limited coverage of sacral neuronal populations in available human spinal cord atlases^27,28^. Identifying the neurons responsible for maintaining urinary continence also provides a framework for investigating how these circuits contribute to lower urinary tract dysfunction. Spinal cord injury remodels bladder afferents and spinal interneuronal circuits^80–82^, with maladaptive plasticity of ascending propriospinal pathways implicated in the development of autonomic dysreflexia^25,83^. Excessive or mistimed recruitment of *Nms*⁺ neurons during bladder contraction could contribute to detrusor-sphincter dyssynergia^84,85^, whereas insufficient recruitment of *Nms*⁺ neurons during bladder filling could compromise urinary continence. Altered afferent drive may further disrupt spinal storage and voiding reflexes and promote detrusor overactivity. Future studies examining injury-induced changes in *Nms*⁺ neuronal excitability and connectivity may help elucidate how circuits that normally preserve continence become maladaptive. The ability of epidural stimulation at distinct spinal levels, as well as sacral neuromodulation, to modulate urine storage, sphincter bursting, and bladder emptying highlights the functional specialization of these spinal circuits^45,57,58,62,86,87^. The molecular identification of spinal continence neurons provides a foundation for investigating the cellular mechanisms underlying these neuromodulatory effects and developing more selective approaches to restoring lower urinary tract function.

### Limitations of the study

Although anatomical tracing revealed projections of *Nms*⁺ neurons toward somatic and sympathetic motor pathways, the functional contribution of their projections to thoracic motor neurons requires further investigation. Furthermore, our experiments establish the contribution of *Nms*-expressing neurons rather than that of neuromedin-S signaling itself. For experimental reasons, functional characterization of EUS activity was restricted to male mice, and the extent to which these physiological observations apply to females remains to be determined^31,65^. Optogenetic experiments were performed under urethane anesthesia, which, despite largely preserving the micturition reflex, may influence sensory processing and spinal neuronal excitability^88^. However, direct optogenetic activation of *Nms*⁺ neurons bypasses their physiological regulation by peripheral and supraspinal inputs. Finally, although our findings support molecular and anatomical correspondence across species, the physiological function of *NMS*⁺ neurons in humans remains unknown.

## RESOURCE AVAILABILITY

### Lead contact

Requests for further information and resources should be directed to and will be fulfilled by the lead contact, Anne M.J. Verstegen

### Materials availability

This study did not generate new unique reagents.

### Data and code availability

Raw and processed single-nucleus RNA-seq and Visium HD spatial transcriptomics data generated in this study will be deposited in the NCBI Gene Expression Omnibus (GEO) and made available upon publication. Additional data supporting the findings of this study are available from the lead contact upon reasonable request.

This study also analyzes publicly available human spinal cord single-nucleus RNA-seq and spatial transcriptomics datasets (GEO: GSE190442 and GSE222322, respectively).

Custom scripts used for transcriptomic analysis, spatial mapping, histological quantification, and fiber photometry analysis will be made publicly available upon publication.

## ACKNOWLEDGMENTS

We are very grateful to Dr. Mark Zeidel, Chair of the Department of Medicine at Beth Israel Deaconess Medical Center (BIDMC), for his encouragement and steadfast commitment to this work. His support and feedback have been invaluable for the success and completion of this project. We thank the Flow Cytometry Core, the Functional Genomics and Bioinformatics Core, the Spatial Technologies Unit at BIDMC, and the Spatial Technology Platform at the Broad Institute for their technical assistance and support. This work was supported by the National Institutes of Health (NIH), National Institute of Diabetes and Digestive and Kidney Diseases (NIDDK), through grants R01DK125708 and R01DK142807 to A.M.J.V., and R01DK113030 (to Mark L. Zeidel, BIDMC); the Swiss National Science Foundation (SNSF; P500PB_206880 to A.M.S.); and the American Urological Association/ Urology Care Foundation Research Scholar Award (1449517 to A.M.S.). This study was recognized with the Swiss Continence Foundation Award.

## AUTHOR CONTRIBUTIONS

Conceptualization, A.M.S. and A.M.J.V.; methodology, A.M.S., A.M.J.V., N.K., R.L., and E.D.L.; investigation, A.M.S., N.K., R.L., M.D.C., and G.M.-M.; formal analysis, A.M.S. and A.M.J.V.; writing – original draft, A.M.S. and A.M.J.V; writing – review & editing, all authors; funding acquisition, A.M.S. and A.M.J.V.; supervision, A.M.J.V.

## SUPPLEMENTAL INFORMATION

Supplemental Figures S1-S14 Data S1

## METHOD DETAILS

### Mice

All animal experiments were conducted in accordance with protocols approved by the Institutional Animal Care and Use Committee (IACUC) of Beth Israel Deaconess Medical Center (protocol #024-2023-2026). Male and female mice aged 6-25 weeks were used throughout the study, with all behavioral and histological assessments performed in animals at least 8 weeks of age. Mice were maintained under standard housing conditions on a 12-h light/dark cycle (lights on at 06:00 and off at 18:00), with food and water available *ad libitum*. Mice were group-housed after weaning (≤5 per cage). Animals undergoing bladder catheter and external urethral sphincter electromyography (EUS-EMG) electrode implantation were individually housed following surgery to prevent interference with the harness. Urodynamic recordings were performed at the end of the experimental sequence to minimize the duration of individual housing and associated isolation stress.

The following mouse lines were used: H2B-TRAP (Jackson Laboratory, strain #029789), Nms^iCre^ (strain #027205), ChAT-eGFP (strain #007902), Fos2A^iCreER^ (TRAP2) (strain #030323), C57BL/6J (strain #000664), and Vgat^Cre^ (Strain #016962). All transgenic mouse lines were bred in-house. Homozygous TRAP2 mice were crossed with homozygous H2B-TRAP mice to generate double-heterozygous Fos2A^iCreER^::H2B-TRAP offspring, which were used for the initial single-nucleus RNA sequencing (snRNA-seq) experiments. Subsequent breeding generated double-homozygous Fos2A^iCreER^::H2B-TRAP mice, which were used for the final two TRAP-based snRNA-seq experiments. Homozygous Nms^iCre^ mice were crossed with wild-type C57BL/6J mice to generate heterozygous Nms^iCre^ offspring for experimental use. Nms-iCre mice were also crossed with ChAT-eGFP mice to generate double-transgenic Nms^iCre^::ChAT-eGFP animals.

Both sexes were included in snRNA-seq, Visium HD spatial transcriptomics, anatomical tracing, and behavioral manipulation experiments. EUS-EMG recordings during chemogenetic activation and optogenetic experiments were performed exclusively in male mice because of the anatomical requirements for these EUS-EMG recordings.

### Human spinal cord tissue

Fresh-frozen human sacral spinal cord tissue (S1-S3) was obtained from AnaBios (San Diego, CA, USA). Tissue samples were obtained from two adult donors: a 55-year-old female and a 45-year-old male without known pathologies affecting the spinal cord. The use of human spinal cord tissue for this study was reviewed by the Committee on Clinical Investigations (CCI) at Beth Israel Deaconess Medical Center and determined not to constitute human subjects research (protocol 2024D000298; April 12, 2024).

### Viral vectors and reagents

Viral vectors were obtained from the Zurich Viral Vector Facility (VVF), Addgene, or Neurotools and their respective titers and catalog numbers are provided below. Viral vectors were delivered into the spinal cord at injection volumes ranging from 30 to 150 nL. For anterograde tracing of *Nms*⁺ neuronal projections, AAV9-EF1a-DIO-mSyp1-tdTomato-WPRE-bGHp(A) (Zurich VVF v991-9; 6.0 x 10^12^ vg/mL) was used. For neuronal silencing experiments, AAV9-hSyn1-DIO-eGFP-2A-FLAG-TeTxLC-WPRE-SV40p(A) (Zurich VVF v322-9; 5.7 x 10^12^ vg/mL) was used, chemogenetic activation was achieved using AAV8-hSyn1-DIO-hM3D(Gq)-mCherry-WPRE-hGHp(A) (Zurich VVF v89-8; 3.0 x 10^12^ vg/mL). For optogenetic experiments, AAV5-Syn-FLEX-ChrimsonR-tdTomato-WPRE-bGHp(A) (Addgene 62723; 2 x 10^12^ GC/mL) was used, and fiber photometry experiments employed AAV-DJ_hSyn1-DIO-jGCaMP8m-WPRE-SV40p(a) (Zurich VVF v628-DJ; 8.0 x 10^12^ vg/mL) to monitor neuronal calcium activity.

For monosynaptic retrograde rabies tracing, AAV5-hSyn1-DIO-TVA950(E66T)-2A-tdTomato-2A-oG(CVS-N2c)-WPRE-bGHp(a) (Zurich VVF v1144-5; 3.4 x 10^12^ vg/mL) was used as the helper virus, followed by Rbv_CVS-n2c-dG-eGFP (envA pseudotyped; Neurotools #230130; 6.3 x 10^9^ ffu/mL) for retrograde labeling of presynaptic neurons.

### General surgical procedures

All survival surgeries were performed under isoflurane anesthesia (4% induction, 1.5-2% maintenance) delivered in oxygen using a precision vaporizer (Kent Scientific VetFlo). Mice were maintained on a heating pad throughout surgery, and ophthalmic ointment (Puralub) was applied to prevent corneal drying. Anesthetic depth was monitored by assessing withdrawal reflexes and respiratory rate. Preoperative analgesia was provided by subcutaneous administration of extended-release meloxicam (4 mg/kg) for surgical procedures not involving laparotomy, or extended-release buprenorphine (Buprenorphine-ER, 1.2 mg/kg, or Ethiqa-XR, 3.25 mg/kg) for procedures requiring laparotomy. Surgical sites were shaved and disinfected with povidone-iodine and alcohol. All procedures were performed under aseptic conditions using sterile surgical instruments, which were sterilized between animals. Following surgery, mice were transferred to a clean, heated recovery cage and monitored until fully awake. Postoperative monitoring was performed daily to assess general condition, mobility, and signs of pain or infection. Animals were allowed to recover before subsequent experimental procedures, as detailed below.

### Spinal cord viral injections

Spinal cord viral injections were performed under isoflurane anesthesia as described above. Mice were positioned in a stereotaxic apparatus (Harvard Apparatus, 75-1810), and a midline incision (10-15 mm) was made over the T12-L2 vertebrae. The L1 vertebra was identified and stabilized using spinal clamps. After a partial laminectomy, viral vectors were delivered (50 nL/min) using glass micropipettes connected to a Nanoliter 2020 microinjection system (World Precision Instruments). The micropipette was inserted into the spinal cord at an angle of approximately 10° in the lateral-to-medial direction, entering approximately 0.15 mm lateral to the dorsal spinal vein. Viral suspensions (30-150 nL per injection site) were delivered at a depth of 0.5-0.6 mm from the dorsal spinal cord surface. To target the L6-S2 spinal cord segments, three to four injections were performed along the rostrocaudal axis, approximately 0.5 mm apart. Following injections, the muscle layer was closed using absorbable Vicryl sutures, and the skin was closed using non-absorbable polypropylene sutures. Animals were allowed at least 3 weeks for viral expression before subsequent experimental procedures.

### Bladder catheter and EUS-EMG electrode implantation

Bladder catheter implantation was performed under isoflurane anesthesia as described above. A midline abdominal incision (∼1 cm) was made, and the abdominal muscles were bluntly dissected to expose the bladder. A polyurethane catheter (3 Fr; Instech Laboratories, C30PU-RJV1307) was inserted into the bladder dome and secured using an 8-0 Prolene purse-string suture. The catheter was tunneled subcutaneously to the back of the neck, exteriorized, and connected to a harness (Instech Laboratories). The abdominal wall was closed using absorbable sutures, and the skin was closed using non-absorbable sutures. Electromyography (EMG) electrodes were implanted into the external urethral sphincter (EUS) during the same surgical procedure. Electrodes were prepared from PFA-coated stainless steel wire (A-M Systems, 790600) by removing approximately 0.2-0.5 mm of insulation from one end and shaping the exposed wire into a hook. Two electrodes were inserted into the EUS bilaterally using a 30G needle, while a third electrode was secured to the abdominal musculature as a ground. The wires were tunneled subcutaneously to the back of the neck and connected to a three-pin connector attached to the harness. Preoperative analgesia consisted of extended-release buprenorphine (Buprenorphine-ER, 1.2 mg/kg, or Ethiqa-XR, 3.25 mg/kg, s.c.). Following surgery, mice received enrofloxacin (5 mg/kg, s.c.) daily for seven days, followed by additional administration as needed until the end of the experiment. Animals were individually housed to prevent catheter or electrode damage and allowed at least seven days of postoperative recovery before experimental recordings.

### Activity-dependent neuronal labeling

Activity-dependent neuronal labeling was performed using Fos2A-iCreER::H2B-TRAP mice. Following surgical implantation of a bladder catheter (described above), mice were allowed to recover for 7 days before undergoing TRAP2 labeling. Awake, freely-moving mice received continuous intravesical saline infusion at a rate of 20 µL/min for 2 h, followed by intraperitoneal administration of 4-hydroxytamoxifen (4-OHT; 50 mg/kg). Saline infusion was continued for an additional 2 h before animals were returned to their home cage. 4-OHT (Sigma-Aldrich, H6278) was initially dissolved in 100% ethanol (20 mg/mL) by shaking at 37 °C for 15 min and subsequently mixed with corn oil. Ethanol was evaporated at 37 °C for 1 h, yielding a final 4-OHT concentration of 10 mg/mL in corn oil. The solution was administered on the day of preparation. All animals underwent the same stimulation protocol, and spinal cord tissue was collected 7 days after TRAP2 labeling for subsequent analyses.

### Single-nucleus RNA sequencing

snRNA-seq was performed on lumbosacral spinal cord tissue collected from Fos2A-iCreER::H2B-TRAP and wild-type C57BL/6J mice. A total of 67 animals (34 males and 33 females) contributed to 13 sequencing samples across five experimental runs. Three sample preparation strategies were employed: enrichment of activity-dependent TRAP-labeled nuclei (TRAP), enrichment of NeuN-positive neuronal nuclei (NeuN), and collection of all nuclei without cell-type-specific enrichment (ALL). Spinal cord segments approximately spanning L6-S2 were collected following brief anesthesia with isoflurane (4-5%) and decapitation. The spinal cord was rapidly extracted by hydraulic extrusion using ice-cold sterile saline, snap-frozen on dry ice, and stored at -80 °C until processing. For TRAP and NeuN samples, nuclei were isolated from frozen spinal cord tissue by mechanical homogenization, followed by purification using sucrose-density centrifugation to remove cellular debris. Briefly, frozen spinal cord tissue was homogenized in 500 µL of ice-cold nuclei isolation buffer (10 mM Tris-HCl, pH 8.0, 320 mM sucrose, 5 mM CaCl₂, 3 mM magnesium acetate, 1 mM DTT, 0.1 mM EDTA, protease inhibitor cocktail, and RNase inhibitor) supplemented with 0.1% Triton X-100. Tissue was dissociated using a Dounce homogenizer with 10-15 strokes of the loose pestle followed by 15-20 strokes of the tight pestle. Following homogenization, the suspension was diluted with nuclei isolation buffer and passed through a 70-µm cell strainer. Nuclei were centrifuged at 3,200 g for 10 min at 4 °C, resuspended in 3 mL of sucrose buffer, and further homogenized for 40-60 s using an Ultra-Turrax homogenizer at the lowest speed. The resulting nuclei suspension was carefully layered over 12.5 mL of high-density sucrose buffer containing 10 mM Tris-HCl (pH 8.0), 1 M sucrose, 3 mM magnesium acetate, and 1 mM DTT, and centrifuged at 3,200 g for 20 min at 4 °C. The purified nuclei pellet was subsequently resuspended for fluorescence-activated nuclei sorting (FANS). Nuclei were initially identified using NucBlue staining to exclude debris, followed by sequential gating based on forward and side scatter characteristics and singlet discrimination. For TRAP samples, mCherry-positive nuclei were selected to enrich for neurons activated during lower urinary tract stimulation. For NeuN samples, nuclei were incubated with mouse anti-NeuN antibody (BioLegend, 834501; 1:500), followed by donkey anti-mouse Alexa Fluor 594 secondary antibody (Thermo Fisher Scientific, A21203; 1:1,000), with each antibody incubation performed for 30 min on ice in PBS containing 0.25% Triton X-100. NeuN-positive nuclei were subsequently isolated by FANS. In Run 4, a female sequencing sample was generated by combining equal numbers of independently sorted TRAP-positive nuclei from five female Fos2A-iCreER::H2B-TRAP mice with NeuN-positive nuclei from two female wild-type mice, yielding a 50:50 ratio for the two populations. Sorted nuclei were collected in cold PBS containing 0.5% bovine serum albumin and RNase inhibitor. TRAP- and NeuN-enriched nuclei were processed using 10x Genomics Chromium Single Cell Gene Expression chemistries, including 3’ kit v3 (Run 1), 5’ kit v2 (Run 2), 5’ kit v3 (Run 3), and 5’ kit v3 (Run 4). For ALL samples (Run 5; four samples originating from six mice, three males and three females), spinal cord tissue was processed using the GEM-X Flex v2 Gene Expression workflow (10x Genomics). Briefly, tissue was fixed in Fixation Buffer B containing 4% formaldehyde for 16-24 h at 4 °C. Following fixation and quenching, tissue was dissociated according to the manufacturer’s Tissue Fixation and Dissociation protocol (CG000783). Nuclei were subsequently isolated by FANS using the same NucBlue, scatter-based, and singlet gating procedures described above. Approximately 5,000-20,000 nuclei were loaded per reaction across the five sequencing runs. Gene expression libraries were prepared according to the corresponding manufacturer’s instructions and sequenced using a Singular Genomics G4 sequencer, targeting ∼30,000 reads per nucleus. Detailed information on samples compositions provided in Supporting Data 1.

### snRNA-seq data processing and analysis

Raw sequencing data were processed using Cell Ranger (10x Genomics, versions 7.1.0-10.0.0) and aligned to the mouse reference genome (mm10-2020-A). Gene expression count matrices were corrected for ambient RNA contamination using CellBender, followed by identification and removal of doublets using scDblFinder. Subsequent analyses were performed in R (v4.4.1) using Seurat (v5.1.0). Quality control filtering was applied consistently across all sequencing runs, retaining nuclei with more than 500 and fewer than 9,000 detected genes, fewer than 60,000 unique molecular identifiers (UMIs), and less than 5% mitochondrial transcript content. Following quality control, gene expression data were normalized using SCTransform. Datasets were integrated across sequencing runs using Harmony to minimize batch-associated variation arising from different samples and sequencing chemistries. Principal component analysis (PCA) was used for dimensionality reduction, followed by uniform manifold approximation and projection (UMAP) for visualization. Graph-based clustering was performed using 30 dimensions at a resolution of 0.5. Major cell populations were annotated based on established cell-type-specific marker genes. Neuronal nuclei were subsequently extracted and independently reprocessed using SCTransform normalization and canonical correlation analysis (CCA)-based integration. Neuronal populations were identified by graph-based clustering using 40 dimensions at a resolution of 0.4. Clusters were manually annotated based on established neuronal markers and differential gene expression. Differential gene expression analysis was performed on the SCT assay using Seurat’s FindAllMarkers function, following PrepSCTFindMarkers to account for differences in sequencing depth across samples. Differentially expressed genes were identified using Seurat’s FindAllMarkers function with the Wilcoxon rank-sum test. For detailed characterization of non-neuronal subpopulations, analyses were restricted to the four all-nuclei samples from Run 5, originating from six mice (three males and three females). Oligodendrocyte-lineage, astroependymal, immune, vascular-associated, and Schwann cell populations were independently subsetted and reprocessed. Following exclusion of off-lineage populations, nuclei were normalized using SCTransform, followed by principal component analysis (PCA), UMAP visualization, and graph-based clustering using the first 15 principal components at a resolution of 0.1. Subpopulations were annotated using canonical marker expression and differential gene expression analysis.

### Visium HD spatial transcriptomics

Spatial transcriptomics was performed using the Visium HD Spatial Gene Expression platform (10x Genomics). Six C57BL/6J mice (three males and three females) were transcardially perfused with ice-cold phosphate-buffered saline (PBS), followed by 10% formalin. Spinal cords were dissected, post-fixed overnight in 10% formalin, and cryoprotected in 25% sucrose. Tissue was subsequently sectioned at 10 µm using a freezing microtome. Spinal cord levels were identified by visual inspection, and three transverse sections from the L6-S1 region were selected from each animal. Free-floating spinal cord sections were mounted onto two Superfrost Plus microscope slides, each containing nine sections from three animals of the same sex (18 sections in total). Both slides were stored at −80 °C until further processing. Sections were stained with hematoxylin and eosin (H&E), imaged, and processed using the Visium HD v1 probe-based gene expression workflow with the Visium Mouse Transcriptome Probe Set v2.0 (10x Genomics). Following probe hybridization and ligation, probe products were transferred onto Visium HD capture slides using the Visium CytAssist instrument (10x Genomics). Gene expression libraries were prepared according to the manufacturer’s instructions and sequenced on an Illumina NovaSeq X Plus platform.

### Spatial transcriptomics data processing and analysis

Raw Visium HD sequencing data were processed using Space Ranger (v3.1.2; 10x Genomics) and aligned to the mouse reference genome (mm10-2020-A). Spatial gene expression matrices were generated at 8-µm bin resolution and imported into R (v4.4.1) using Seurat (v5.1.0). Gene expression data were log-normalized using Seurat’s NormalizeData function, followed by identification of highly variable genes. To integrate spatial transcriptomics with the snRNA-seq reference atlas, reference-based cell-type label transfer was performed using robust cell type decomposition (RCTD). Given the large number of spatial bins, a representative subset of 50,000 bins per slide was selected using leverage-score-based sketching implemented in Seurat. RCTD was performed in doublet mode using the annotated lumbosacral spinal cord snRNA-seq atlas as reference, retaining neuronal and non-neuronal populations represented by at least 25 nuclei. Cell-type predictions were subsequently projected from the sketched subset to the complete 8-µm spatial dataset using Seurat’s ProjectData function. Spatial distributions of individual genes and predicted cell populations were visualized in relation to spinal cord anatomy. The resulting spatial annotations were harmonized with the final neuronal atlas classification to examine the anatomical distribution of molecularly defined neuronal populations. Spatial density maps of neuronal populations were generated from projected RCTD assignments at 8-µm bin resolution. Two-dimensional Gaussian kernel density estimation was performed using the MASS package in R. Density estimates were weighted by the number of bins assigned to each neuronal population and restricted to tissue-covered regions. A common density scale, based on the 99th percentile of estimated density values, was applied across neuronal populations and representative sections to facilitate comparisons of their spatial distributions.

### Tissue collection, perfusion, and sectioning

For histological analyses, mice were deeply anesthetized with 7% chloral hydrate and transcardially perfused with cold PBS, followed by 10% formalin. Brains and spinal cords were dissected and postfixed overnight in 10% formalin at 4 °C, followed by cryoprotection in 25% sucrose for 24-48 h. Tissues were sectioned using a freezing microtome (Leica SM2000R), with brain sections collected coronally and spinal cord sections collected transversely or horizontally. Sections were cut at 30-40 µm, except for in situ hybridization experiments, for which 10-µm sections were prepared. Sections were stored in PBS containing 0.02% sodium azide at 4 °C until further processing.

### Immunofluorescence and imaging

Immunohistochemistry was performed on free-floating brain and spinal cord sections. Sections were blocked for 1 h in 3% normal donkey serum (NDS) containing 0.25% Triton X-100 and incubated overnight at room temperature with primary antibodies. Following PBS washes, sections were incubated with species-appropriate fluorophore-conjugated secondary antibodies (1:1,000) for 1-3 h at room temperature. Sections were mounted onto gelatin-coated slides, counterstained with DAPI (ThermoFisher Scientific, 62248, 1:1000) and/or Neurotrace 640/660 (ThermoFisher Scientific, N21483, 1:500), and coverslipped using Mowiol.

Primary antibodies included rabbit anti-DsRed (Clontech, 632496; 1:2,000), rabbit anti-c-Fos (Cell Signaling Technology, 2250; 1:1,000), chicken anti-GFP (Thermo Fisher Scientific, A10262; 1:2,000), goat anti-ChAT (Millipore, AB144P; 1:250), mouse anti-TH (Millipore, MAB318; 1:1,000), goat anti-CTb (List Biological Laboratories, 703; 1:2,000), and mouse anti-NeuN (BioLegend, 834501; 1:500). Secondary antibodies included donkey anti-guinea pig Alexa Fluor 647 (Jackson ImmunoResearch, 706-605-148), donkey anti-chicken Alexa Fluor 488 and 647 (Jackson ImmunoResearch, 703-545-155 and 703-605-155), donkey anti-mouse Alexa Fluor 647 (Life Technologies, A-31571), donkey anti-rabbit Alexa Fluor 594 and 647 (Life Technologies, A-21207 and A32795), and donkey anti-goat Alexa Fluor 488 and 647 (Life Technologies, A11055 and A32849). Whole-slide fluorescence imaging was performed using an Olympus BX63 microscope with CellSens software. High-resolution representative images and confocal Z-stacks were acquired using a Leica Stellaris 5 confocal microscope and processed using LAS X software.

### RNAscope fluorescent in situ hybridization in mouse tissue

RNAscope fluorescent in situ hybridization was performed on 10-µm spinal cord cryosections using the RNAscope Multiplex Fluorescent v2 Assay (Advanced Cell Diagnostics, 323100), following the manufacturer’s instructions with minor modifications. Sections were pretreated with hydrogen peroxide, followed by antigen target retrieval for 7.5 min and protease III treatment for 30 min at 40 °C. Target probes were hybridized for 2 h at 40 °C, followed by sequential signal amplification (AMP1-3) and HRP-mediated fluorescent detection using Opal 520, 570, and 650 fluorophores, with HRP blocking between detection steps. Probes included Mm-*Nms* (472331), Mm-*Slc17a6* (319171), Mm-*Slc32a1* (319191), and *eGFP* (400281). Sections were counterstained with DAPI, coverslipped, and imaged using fluorescence or confocal microscopy as described above. *Nms*/*Slc17a6* co-expression was quantified in 1,496 *Nms*-positive neurons from seven mice.

### RNAscope fluorescent in situ hybridization in human tissue

Tissues were postfixed overnight in 4% paraformaldehyde (PFA), followed by sequential cryoprotection in 10%, 20%, and 30% sucrose solutions. Each incubation was performed overnight, with the final 30% sucrose incubation extended until the tissue sank. Transverse sections (14 µm) were cut using a cryostat and mounted onto microscope slides. To reduce tissue autofluorescence, sections were exposed to multispectral LED illumination for 72 h before in situ hybridization. RNAscope fluorescent in situ hybridization was performed using the RNAscope Multiplex Fluorescent v2 Assay (Advanced Cell Diagnostics, 323100), following the protocol described above. The following human-specific probes were used: Hs-*NMS* (1210741), Hs-*SLC17A6*-O1 (558401), and Hs-*CHAT* (450671).

### Anatomical mapping and quantification

*Nms*⁺ cell positions, spinal cord boundaries, and central canal coordinates were manually recorded in Fiji. Rostro-caudal positions were calculated from the section sampling intervals, and mediolateral coordinates were referenced to the central canal. Cell counts and spatial density maps were generated in R, with density estimates restricted to the anatomical boundaries of the spinal cord. For detailed anatomical reconstruction of the L6-S1 region, 21 sections from seven mice (three sections per animal) were aligned to an averaged L6-S1 spinal cord template using BigWarp in Fiji. Cells were assigned to laminae I-X using manually delineated anatomical boundaries. Transformed cell coordinates were used to generate two-dimensional kernel density maps and mediolateral and dorsoventral distribution profiles.

TRAP and c-Fos colocalization was quantified in lumbosacral spinal cord sections using Fiji. Fluorescence channels were thresholded and segmented, with watershed separation of adjacent nuclei. TRAP⁺/c-Fos⁻, TRAP⁻/c-Fos⁺, and double-positive nuclei were quantified across entire transverse sections and within manually delineated dorsal gray commissure (DGC) regions of interest. The proportion of each population was calculated relative to the total number of labeled nuclei. For rostro-caudal analysis of activity-tagged neurons, TRAP⁺ nuclei were quantified in serial spinal cord sections and summarized in 500-µm intervals. TRAP and c-Fos colocalization was evaluated in 27 L6-S1 sections from three mice; rostro-caudal TRAP counts were assessed in three mice.

### Anterograde viral tracing

Anterograde tracing was performed in Nms^iCre^ (n = 4) and Vgat^Cre^ (n = 3) mice using a Cre-dependent AAV expressing synaptophysin-tdTomato (AAV9-EF1a-DIO-mSyp1-tdTomato). Viral injections targeted the dorsal gray commissure of the L6-S1 spinal cord, as described above. Following at least three weeks of viral expression, mice were transcardially perfused, and brain and spinal cord tissues were collected for histological analysis. Synaptophysin-tdTomato-labelled projections were examined in serial sections to identify the anatomical distribution of putative axonal terminals throughout the central nervous system.

### Retrograde CTb tracing

Retrograde tracer injection in the EUS was performed under isoflurane anesthesia. Mice were positioned supine, and a low midline laparotomy was performed to expose the bladder and urethra.

Under a surgical microscope, Cholera Toxin subunit-B (CTb) injections (0.5-1 µL per site) were performed directly into the EUS at two to three sites using a glass micropipette. The abdominal wall was closed using absorbable Vicryl sutures, and the skin was closed using non-absorbable polypropylene sutures. Three days after injection, animals were transcardially perfused, and spinal cords were collected for histological analysis.

### Monosynaptic retrograde rabies tracing

Monosynaptic retrograde tracing was performed in Nms^iCre^ mice (n = 4). AAV5-hSyn1-DIO-TVA950(E66T)-2A-tdTomato-2A-oG(CVS-N2c) was injected into the DGC of the L6-S1 spinal cord, using the surgical approach described above. Three weeks later, a second spinal injection was performed to deliver Rbv_CVS-n2c-dG-eGFP into the same region. Animals were transcardially perfused seven days after the second injection, and brain, spinal cord, and dorsal root ganglia were collected for histological analysis. Retrogradely labeled neurons were examined in serial sections to identify the anatomical distribution of monosynaptic inputs to lumbosacral *Nms*⁺ neurons.

### Intracranial optic fiber implantation

For fiber photometry recordings of Nms⁺ neuronal projections in the lPAG/vlPAG, optical fibers were stereotaxically implanted one week after spinal cord injections of AAV-DIO-jGCaMP8m. Mice were anesthetized with isoflurane and positioned in a stereotaxic apparatus as described above. A midline incision was made to expose the skull, and a small craniotomy was performed above the target region. An optical fiber (400 µm core diameter, 0.66 NA; Doric Lenses, MFC_400/430-0.66_3mm_MF1.25_FLT) was slowly lowered into the caudal lateral/ventrolateral PAG using the following stereotaxic coordinates relative to bregma: anteroposterior (AP), −4.75 mm; mediolateral (ML), 0.5 mm; dorsoventral (DV), −2.4 mm. The fiber assembly was secured to the skull using dental cement. Animals were allowed to recover for at least three weeks after spinal viral injections before subsequent fiber photometry recordings.

### Urodynamic and EUS-EMG recordings

Cystometric recordings were performed in awake, freely behaving mice following at least seven days of recovery from bladder catheter implantation. The bladder catheter was connected to a syringe pump with an in-line pressure transducer, allowing continuous intravesical infusion of sterile saline (20 µL/min) and simultaneous measurement of bladder pressure. Pressure signals were acquired using a PowerLab data acquisition system and LabChart software (ADInstruments). When external urethral sphincter electromyography (EUS-EMG) was performed, implanted electrodes were connected to a Model 1700 Differential AC Amplifier (A-M Systems). EMG signals were amplified, band-pass filtered (1 Hz -1 kHz), and acquired at a sampling frequency of 4 kHz using PowerLab and LabChart. Bladder pressure and EUS-EMG activity were recorded simultaneously during repeated bladder filling and voiding cycles. For terminal optogenetic experiments, simultaneous cystometry and EUS-EMG recordings were performed under urethane anesthesia (1.2 g/kg), administered as two equal doses intravenously via the tail vein and subcutaneously. Animals were maintained on a heated platform, and bladder pressure and EUS activity were continuously recorded before, during, and after optical stimulation, as described below.

### Fiber photometry recordings and analysis

Fiber photometry was performed in awake, freely behaving mice using a dual-wavelength system (Doric Lenses), as previously described^65^. Calcium-dependent fluorescence from *Nms*⁺ axonal terminals in the caudal lateral/ventrolateral periaqueductal gray (PAG) was recorded using 465-nm excitation (modulated at 515 Hz), while 405-nm excitation (modulated at 211 Hz) served as an isosbestic reference signal. Fluorescence and bladder pressure were recorded simultaneously during continuous intravesical saline infusion (20 µL/min) using PowerLab and LabChart (ADInstruments). Fluorescence signals were demodulated, resampled to 60 Hz, and low-pass filtered (1 Hz). Photobleaching was corrected using biexponential baseline fitting, followed by regression-based correction using the 405-nm reference signal. Corrected fluorescence was expressed as ΔF/F₀ (%) and converted to Z-scores. For event-aligned analysis, fluorescence and bladder pressure signals were extracted from 60 s before to 60 s after peak detrusor pressure (time zero) during individual voiding events. Control events were generated by randomly selecting time points during the bladder storage phase (shuffled events) and analyzed using the same 2 min time windows. Traces were averaged per animal. Data were processed using custom MATLAB scripts.

### Micturition video thermography

Micturition video thermography (MVT) was performed as previously described^89^. Briefly, mice received a subcutaneous injection of 1 mL 5% dextrose solution before being individually placed in bottomless enclosures positioned over filter paper. Micturition behavior was recorded for 2-3 h using an overhead thermal camera (FLIR A65). Voiding events were identified from thermal recordings using ResearchIR software (FLIR), and urine spot areas were quantified using ImageJ (NIH). Urine volumes were estimated using previously established calibration curves. Voiding frequency, volume per void, location of urine spots, and time until the first void were assessed. Immediately before the start of the experiment, the bladder of each mouse was manually expressed to ensure that all animals began testing with an empty bladder.

### Behavioral recordings following neuronal silencing

Mice underwent an initial MVT acclimatization session followed by baseline recordings before spinal viral injections. Following surgery, 2 h MVT recordings were performed weekly for three consecutive weeks to assess changes in micturition behavior. Animals were subsequently perfused for histological validation of the viral injection.

### Behavioral and urodynamic recordings following chemogenetic activation

Following at least three weeks of viral expression, mice received deschloroclozapine (DCZ, 0.5 mg/kg, i.p.) or saline (vehicle, 150 µL, i.p.) 15 min before MVT recordings. Each recording lasted 3 h, with both conditions tested twice in an alternating sequence. Measurements were averaged across the two sessions for each condition. Animals subsequently underwent CMG, with or without concurrent EUS-EMG recordings. Baseline recordings were acquired for 1-2 h before administration of DCZ (0.5 mg/kg, i.p.) or saline (150 µL, i.p.), followed by continued recordings to assess changes in bladder pressure and EUS activity. Animals were subsequently perfused for histological validation of the viral injection.

### Optogenetic stimulation

Terminal optogenetic experiments were performed under urethane anesthesia (1.2 g/kg), as described above. Bladder catheter and EUS-EMG electrodes were implanted, and the lumbosacral spinal cord was re-exposed at the previous surgical access site. An optical fiber (200 µm core diameter, 0.39 NA; RWD Life Science) was positioned directly above the L6-S1 dorsal spinal cord surface without penetrating the dura mater. Optogenetic stimulation was delivered using a PlexBright LED system (Plexon). Power at the fiber tip was approximately 7 mW at 620 nm and 8 mW at 465 nm, corresponding to tip irradiances of 223 and 255 mW/mm², respectively. Stimulation frequencies of 2, 5, 10, and 20 Hz were tested using a constant 10% duty cycle. Each stimulation train lasted 5 s, followed by a 115 s interval without stimulation. Stimulation with 465 nm light at 20 Hz served as a wavelength control. Bladder pressure and EUS-EMG activity were recorded simultaneously before, during, and after stimulation.

### Analysis of publicly available human spinal cord data

Post-quality-control aggregated gene expression counts and associated metadata from the published human spinal cord snRNA-seq dataset (Yadav et al.^28^; GEO: GSE190442) were imported into R. Neuronal nuclei were selected using the original top-level annotations, and the published neuronal subtype annotations were retained. Expression of *NMS*, *SLC17A6*, and *SLC32A1* was visualized across the 35 neuronal populations (3,153 neuronal nuclei).

High-confidence one-to-one mouse–human gene orthologs were obtained from Ensembl BioMart (May 2025 archive). Ortholog pairs were retained if the corresponding genes were present in both datasets, and ambiguous mappings were excluded, yielding 14,708 unique ortholog pairs. Mouse and human excitatory neuronal populations were compared using gene-centered Pearson correlations of cluster-level average expression profiles. Mouse neuronal populations were grouped according to the anatomical category of their best-matching human excitatory population (dorsal, intermediate, or ventral).

Processed human spinal cord Visium data and corresponding histological images, spatial coordinates, and scale factors were obtained from GEO (GSE222322; Yadav et al.^28^). Sections annotated as L5/S1 were selected for visualization (six sections from Donor47). The spatial distribution of *NMS* transcripts was visualized in the representative section Sample12_Donor47 (GSM6919916), with spots containing detectable *NMS* transcripts displayed in red and spots without detectable transcripts displayed in gray.

## QUANTIFICATION AND STATISTICAL ANALYSIS

Statistical analyses were performed using GraphPad Prism (v10.6.1). Data are presented as mean ± standard error of the mean (SEM), with individual animals shown where applicable. Biological replicates represent individual animals, and repeated measurements or recording events were averaged within animals prior to group-level statistical analysis. MVT recordings were scored by an investigator who as unaware of the treatment condition of each recording. Sample sizes, statistical tests, and exact P values are reported in the corresponding figure legends.

Comparisons between two paired conditions were performed using two-tailed paired Student’s t-tests. Longitudinal measurements following neuronal silencing were analyzed using repeated-measures one-way ANOVA with Geisser-Greenhouse correction or mixed-effects models when a measurement was missing. Dunnett’s multiple-comparisons test was used to compare post-intervention measurements with baseline. Optogenetic experiments were analyzed using repeated-measures mixed-effects models to account for the missing measurement, followed by Dunnett’s multiple-comparisons tests against the control condition.

Outliers were identified using the robust regression and outlier removal (ROUT) method with a false discovery rate of Q = 1%. One measurement was excluded from the week 3 void-volume analysis following neuronal silencing, and one data point was excluded from the latency-to-first-void analysis during chemogenetic activation. Differential gene expression in snRNA-seq datasets was assessed using the Wilcoxon rank-sum test implemented in Seurat, as described above. Statistical significance was defined as P < 0.05.

## REFERENCES

1. Fowler, C.J., Griffiths, D., and de Groat, W.C. (2008). The neural control of micturition. Nat Rev Neurosci 9, 453–466. 10.1038/nrn2401.

2. de Groat, W.C., Griffiths, D., and Yoshimura, N. (2015). Neural control of the lower urinary tract. Compr Physiol 5, 327–396. 10.1002/cphy.c130056.

3. Birder, L.A., and de Groat, W.C. (1993). Induction of c-fos expression in spinal neurons by nociceptive and nonnociceptive stimulation of LUT. Am J Physiol 265, R326–333. 10.1152/ajpregu.1993.265.2.R326.

4. Marson, L. (1997). Identification of central nervous system neurons that innervate the bladder body, bladder base, or external urethral sphincter of female rats: a transneuronal tracing study using pseudorabies virus. J Comp Neurol 389, 584–602.

5. D’Amico, S.C., and Collins, W.F., 3rd (2012). External urethral sphincter motor unit recruitment patterns during micturition in the spinally intact and transected adult rat. J Neurophysiol 108, 2554–2567. 10.1152/jn.00927.2011.

6. Danziger, Z.C., and Grill, W.M. (2017). Sensory feedback from the urethra evokes state-dependent lower urinary tract reflexes in rat. J Physiol 595, 5687–5698. 10.1113/jp274191.

7. Milsom, I., and Gyhagen, M. (2019). The prevalence of urinary incontinence. Climacteric 22, 217–222. 10.1080/13697137.2018.1543263.

8. Bishop, C., Rodriguez-Cairoli, F., Hagens, A., Bermudez, M.A., Kerrebroeck, P.V., and Collen, S. (2025). Prevalence, Socioeconomic, and Environmental Costs of Urinary Incontinence in the European Union. Eur Urol 88, 157–166. 10.1016/j.eururo.2025.05.025.

9. Coyne, K.S., Wein, A., Nicholson, S., Kvasz, M., Chen, C.I., and Milsom, I. (2014). Economic burden of urgency urinary incontinence in the United States: a systematic review. J Manag Care Pharm 20, 130–140. 10.18553/jmcp.2014.20.2.130.

10. Coyne, K.S., Sexton, C.C., Thompson, C.L., Milsom, I., Irwin, D., Kopp, Z.S., Chapple, C.R., Kaplan, S., Tubaro, A., Aiyer, L.P., and Wein, A.J. (2009). The prevalence of lower urinary tract symptoms (LUTS) in the USA, the UK and Sweden: results from the Epidemiology of LUTS (EpiLUTS) study. BJU Int 104, 352–360. 10.1111/j.1464-410X.2009.08427.x.

11. Milsom, I., Kaplan, S.A., Coyne, K.S., Sexton, C.C., and Kopp, Z.S. (2012). Effect of bothersome overactive bladder symptoms on health-related quality of life, anxiety, depression, and treatment seeking in the United States: results from EpiLUTS. Urology 80, 90–96. 10.1016/j.urology.2012.04.004.

12. Blok, B.F., de Weerd, H., and Holstege, G. (1997). The pontine micturition center projects to sacral cord GABA immunoreactive neurons in the cat. Neurosci Lett 233, 109–112. 10.1016/s0304-3940(97)00644-7.

13. Sie, J.A., Blok, B.F., de Weerd, H., and Holstege, G. (2001). Ultrastructural evidence for direct projections from the pontine micturition center to glycine-immunoreactive neurons in the sacral dorsal gray commissure in the cat. J Comp Neurol 429, 631–637. 10.1002/1096-9861(20010122)429:4<631::aid-cne9>3.0.co;2-m.

14. Blok, B.F., van Maarseveen, J.T., and Holstege, G. (1998). Electrical stimulation of the sacral dorsal gray commissure evokes relaxation of the external urethral sphincter in the cat. Neurosci Lett 249, 68–70. 10.1016/s0304-3940(98)00382-6.

15. de Groat, W.C., Nadelhaft, I., Milne, R.J., Booth, A.M., Morgan, C., and Thor, K. (1981). Organization of the sacral parasympathetic reflex pathways to the urinary bladder and large intestine. J Auton Nerv Syst 3, 135–160. 10.1016/0165-1838(81)90059-x.

16. Harrington, A.M., Caraballo, S.G., Maddern, J.E., Grundy, L., Castro, J., and Brierley, S.M. (2019). Colonic afferent input and dorsal horn neuron activation differs between the thoracolumbar and lumbosacral spinal cord. Am J Physiol Gastrointest Liver Physiol 317, G285–g303. 10.1152/ajpgi.00013.2019.

17. Sakamoto, H., Matsuda, K., Zuloaga, D.G., Hongu, H., Wada, E., Wada, K., Jordan, C.L., Breedlove, S.M., and Kawata, M. (2008). Sexually dimorphic gastrin releasing peptide system in the spinal cord controls male reproductive functions. Nat Neurosci 11, 634–636. 10.1038/nn.2126.

18. Honda, C.N. (1985). Visceral and somatic afferent convergence onto neurons near the central canal in the sacral spinal cord of the cat. J Neurophysiol 53, 1059–1078. 10.1152/jn.1985.53.4.1059.

19. Krotov, V., Tokhtamysh, A., Safronov, B.V., Belan, P., and Voitenko, N. (2019). High-threshold primary afferent supply of spinal lamina X neurons. Pain 160, 1982–1988. 10.1097/j.pain.0000000000001586.

20. Qin, C., and Foreman, R.D. (2004). Viscerovisceral convergence of urinary bladder and colorectal inputs to lumbosacral spinal neurons in rats. Neuroreport 15, 467–471. 10.1097/00001756-200403010-00017.

21. Malykhina, A.P. (2007). Neural mechanisms of pelvic organ cross-sensitization. Neuroscience 149, 660–672. 10.1016/j.neuroscience.2007.07.053.

22. Sathyamurthy, A., Johnson, K.R., Matson, K.J.E., Dobrott, C.I., Li, L., Ryba, A.R., Bergman, T.B., Kelly, M.C., Kelley, M.W., and Levine, A.J. (2018). Massively Parallel Single Nucleus Transcriptional Profiling Defines Spinal Cord Neurons and Their Activity during Behavior. Cell Rep 22, 2216–2225. 10.1016/j.celrep.2018.02.003.

23. Russ, D.E., Cross, R.B.P., Li, L., Koch, S.C., Matson, K.J.E., Yadav, A., Alkaslasi, M.R., Lee, D.I., Le Pichon, C.E., Menon, V., and Levine, A.J. (2021). A harmonized atlas of mouse spinal cord cell types and their spatial organization. Nat Commun 12, 5722. 10.1038/s41467-021-25125-1.

24. Skinnider, M.A., Gautier, M., Teo, A.Y.Y., Kathe, C., Hutson, T.H., Laskaratos, A., de Coucy, A., Regazzi, N., Aureli, V., James, N.D., et al. (2024). Single-cell and spatial atlases of spinal cord injury in the Tabulae Paralytica. Nature 631, 150–163. 10.1038/s41586-024-07504-y.

25. Soriano, J.E., Hudelle, R., Mahe, L., Gautier, M., Teo, A.Y.Y., Skinnider, M.A., Laskaratos, A., Ceto, S., Kathe, C., Hutson, T., et al. (2025). A neuronal architecture underlying autonomic dysreflexia. Nature 646, 1167–1177. 10.1038/s41586-025-09487-w.

26. Roome, R.B., Yadav, A., Flores, L., Puarr, A.K., Nardini, D., Richardson, A., Waclaw, R.R., Arkell, R.M., Menon, V., Johnson, J.E., and Levine, A.J. (2026). Ontogeny of the spinal cord dorsal horn. Science 391, eadx5781. 10.1126/science.adx5781.

27. Zhang, D., Chen, Y., Wei, Y., Chen, H., Wu, Y., Wu, L., Li, J., Ren, Q., Miao, C., Zhu, T., et al. (2024). Spatial transcriptomics and single-nucleus RNA sequencing reveal a transcriptomic atlas of adult human spinal cord. Elife 12. 10.7554/eLife.92046.

28. Yadav, A., Matson, K.J.E., Li, L., Hua, I., Petrescu, J., Kang, K., Alkaslasi, M.R., Lee, D.I., Hasan, S., Galuta, A., et al. (2023). A cellular taxonomy of the adult human spinal cord. Neuron 111, 328–344.e327. 10.1016/j.neuron.2023.01.007.

29. DeNardo, L.A., Liu, C.D., Allen, W.E., Adams, E.L., Friedmann, D., Fu, L., Guenthner, C.J., Tessier-Lavigne, M., and Luo, L. (2019). Temporal evolution of cortical ensembles promoting remote memory retrieval. Nat Neurosci 22, 460–469. 10.1038/s41593-018-0318-7.

30. Kovács, K.J. (2008). Measurement of immediate-early gene activation-c-fos and beyond. J Neuroendocrinol 20, 665–672. 10.1111/j.1365-2826.2008.01734.x.

31. Karnup, S., Hashimoto, M., Cho, K.J., Beckel, J., de Groat, W., and Yoshimura, N. (2024). Sexual Dimorphism of Spinal Neural Circuits Controlling the Mouse External Urethral Sphincter With and Without Spinal Cord Injury. J Comp Neurol 532, e25658. 10.1002/cne.25658.

32. Nadelhaft, I., and Vera, P.L. (2001). Separate urinary bladder and external urethral sphincter neurons in the central nervous system of the rat: simultaneous labeling with two immunohistochemically distinguishable pseudorabies viruses. Brain Res 903, 33–44. 10.1016/s0006-8993(01)02349-6.

33. DeFinis, J.H., and Hou, S. (2021). Dual-Pseudorabies Viral Tracing for Spinal Tyrosine Hydroxylase Interneurons Involved in Segmental Micturition Reflex Circuitry in Spinal Cord Injured Rats. Neurotrauma Rep 2, 660–668. 10.1089/neur.2021.0045.

34. Karnup, S.V., and De Groat, W.C. (2020). Mapping of spinal interneurons involved in regulation of the lower urinary tract in juvenile male rats. IBRO Rep 9, 115–131. 10.1016/j.ibror.2020.07.002.

35. De Groat, W.C., and Lalley, P.M. (1972). Reflex firing in the lumbar sympathetic outflow to activation of vesical afferent fibres. J Physiol 226, 289–309. 10.1113/jphysiol.1972.sp009985.

36. de Groat, W.C., and Theobald, R.J. (1976). Reflex activation of sympathetic pathways to vesical smooth muscle and parasympathetic ganglia by electrical stimulation of vesical afferents. J Physiol 259, 223–237. 10.1113/jphysiol.1976.sp011463.

37. Rao, Y., Gao, Z., Li, X., Li, X., Li, J., Liang, S., Li, D., Zhai, J., Yan, J., Yao, J., and Chen, X. (2022). Ventrolateral Periaqueductal Gray Neurons Are Active During Urination. Front Cell Neurosci 16, 865186. 10.3389/fncel.2022.865186.

38. Yan, J., Gao, Z., Li, X., Li, J., Yuan, C., Liang, S., Li, J., Deng, G., Yin, L., Pang, S., et al. (2025). SST neurons in the periaqueductal gray regulate urination and bladder function. Commun Biol 8, 639. 10.1038/s42003-025-08069-w.

39. Drake, M.J., Fowler, C.J., Griffiths, D., Mayer, E., Paton, J.F., and Birder, L. (2010). Neural control of the lower urinary and gastrointestinal tracts: supraspinal CNS mechanisms. Neurourol Urodyn 29, 119–127. 10.1002/nau.20841.

40. Liu, Y., Allen, G.V., and Downie, J.W. (2007). Parabrachial nucleus influences the control of normal urinary bladder function and the response to bladder irritation in rats. Neuroscience 144, 731–742. 10.1016/j.neuroscience.2006.09.051.

41. Verstegen, A.M.J., Klymko, N., Zhu, L., Mathai, J.C., Kobayashi, R., Venner, A., Ross, R.A., VanderHorst, V.G., Arrigoni, E., Geerling, J.C., and Zeidel, M.L. (2019). Non-Crh Glutamatergic Neurons in Barrington’s Nucleus Control Micturition via Glutamatergic Afferents from the Midbrain and Hypothalamus. Curr Biol 29, 2775–2789.e2777. 10.1016/j.cub.2019.07.009.

42. Keller, J.A., Chen, J., Simpson, S., Wang, E.H., Lilascharoen, V., George, O., Lim, B.K., and Stowers, L. (2018). Voluntary urination control by brainstem neurons that relax the urethral sphincter. Nat Neurosci 21, 1229–1238. 10.1038/s41593-018-0204-3.

43. Hou, X.H., Hyun, M., Taranda, J., Huang, K.W., Todd, E., Feng, D., Atwater, E., Croney, D., Zeidel, M.L., Osten, P., and Sabatini, B.L. (2016). Central Control Circuit for Context-Dependent Micturition. Cell 167, 73–86.e12. 10.1016/j.cell.2016.08.073.

44. Abud, E.M., Ichiyama, R.M., Havton, L.A., and Chang, H.H. (2015). Spinal stimulation of the upper lumbar spinal cord modulates urethral sphincter activity in rats after spinal cord injury. Am J Physiol Renal Physiol 308, F1032–1040. 10.1152/ajprenal.00573.2014.

45. Medina-Aguiñaga, D., Hoey, R.F., Wilkins, N.L., Ugiliweneza, B., Fell, J., Harkema, S.J., and Hubscher, C.H. (2023). Mid-lumbar (L3) epidural stimulation effects on bladder and external urethral sphincter in non-injured and chronically transected urethane-anesthetized rats. Sci Rep 13, 12258. 10.1038/s41598-023-39388-9.

46. Yoshimura, N., Seki, S., Erickson, K.A., Erickson, V.L., Hancellor, M.B., and de Groat, W.C. (2003). Histological and electrical properties of rat dorsal root ganglion neurons innervating the lower urinary tract. J Neurosci 23, 4355–4361. 10.1523/jneurosci.23-10-04355.2003.

47. de Rijk, M.M., Fernández Chadily, S., Knops, A., Schoutens, Y., and Verstegen, A.M.J. (2026). The periaqueductal gray and its role in the neural control of lower urinary tract function. Auton Neurosci 265, 103413. 10.1016/j.autneu.2026.103413.

48. de Groat, W.C., and Wickens, C. (2013). Organization of the neural switching circuitry underlying reflex micturition. Acta Physiol (Oxf) 207, 66–84. 10.1111/apha.12014.

49. Jiang, H.H., Salcedo, L.B., Song, B., and Damaser, M.S. (2010). Pelvic floor muscles and the external urethral sphincter have different responses to applied bladder pressure during continence. Urology 75, 1515.e1511–1517. 10.1016/j.urology.2009.11.065.

50. Agyeman, K.A., Lee, D.J., Abedi, A., Sakellaridi, S., Kreydin, E.I., Russin, J., Lo, Y.T., Wu, K., Choi, W., Iyer, S., et al. (2025). Human spinal cord activation during filling and emptying of the bladder. Nat Commun 16, 6506. 10.1038/s41467-025-61470-1.

51. Shefchyk, S.J. (2001). Sacral spinal interneurones and the control of urinary bladder and urethral striated sphincter muscle function. J Physiol 533, 57–63. 10.1111/j.1469-7793.2001.0057b.x.

52. Karnup, S. (2021). Spinal interneurons of the lower urinary tract circuits. Auton Neurosci 235, 102861. 10.1016/j.autneu.2021.102861.

53. Satchell, P., and Vaughan, C. (1988). Hypogastric nerve activity to the feline bladder during slow filling. J Auton Nerv Syst 25, 41–47. 10.1016/0165-1838(88)90006-9.

54. Slack, B.E., and Downie, J.W. (1983). Pharmacological analysis of the responses of the feline urethra to autonomic nerve stimulation. J Auton Nerv Syst 8, 141–160. 10.1016/0165-1838(83)90100-5.

55. Shefchyk, S.J. (2002). Spinal cord neural organization controlling the urinary bladder and striated sphincter. Prog Brain Res 137, 71–82. 10.1016/s0079-6123(02)37008-0.

56. Chacon, C., Nwachukwu, C.V., Shahsavani, N., Cowley, K.C., and Chopek, J.W. (2023). Lumbar V3 interneurons provide direct excitatory synaptic input onto thoracic sympathetic preganglionic neurons, linking locomotor, and autonomic spinal systems. Front Neural Circuits 17, 1235181. 10.3389/fncir.2023.1235181.

57. Hoey, R.F., Medina-Aguiñaga, D., Khalifa, F., Ugiliweneza, B., Zdunowski, S., Fell, J., Naglah, A., El-Baz, A.S., Herrity, A.N., Harkema, S.J., and Hubscher, C.H. (2021). Bladder and bowel responses to lumbosacral epidural stimulation in uninjured and transected anesthetized rats. Sci Rep 11, 3268. 10.1038/s41598-021-81822-3.

58. Wilkins, N.L., Medina-Aguiñaga, D., Hoey, R.F., Fell, J., Harkema, S.J., and Hubscher, C.H. (2025). Bladder Responses to Thoracolumbar Epidural Stimulation in Female Urethane-Anesthetized Rats with Graded Contusion Spinal Cord Injuries. J Neurotrauma 42, 229–241. 10.1089/neu.2024.0209.

59. Fuller-Jackson, J.P., Yang, Z.A., Wiedmann, N.M., Watson, A., Jenkins, N.E.C., Keast, J.R., and Osborne, P.B. (2025). A 3D Atlas of Visceral and Somatic Pelvic Motor Neurons in Whole Mounts of Female and Male Rat Spinal Cords. J Comp Neurol 533, e70109. 10.1002/cne.70109.

60. Boggs, J.W., Wenzel, B.J., Gustafson, K.J., and Grill, W.M. (2006). Frequency-dependent selection of reflexes by pudendal afferents in the cat. J Physiol 577, 115–126. 10.1113/jphysiol.2006.111815.

61. Thor, K.B., and de Groat, W.C. (2010). Neural control of the female urethral and anal rhabdosphincters and pelvic floor muscles. Am J Physiol Regul Integr Comp Physiol 299, R416–438. 10.1152/ajpregu.00111.2010.

62. Chang, H.H., Yeh, J.C., Ichiyama, R.M., Rodriguez, L.V., and Havton, L.A. (2018). Mapping and neuromodulation of lower urinary tract function using spinal cord stimulation in female rats. Exp Neurol 305, 26–32. 10.1016/j.expneurol.2018.03.007.

63. Blok, B.F., and Holstege, G. (1997). Ultrastructural evidence for a direct pathway from the pontine micturition center to the parasympathetic preganglionic motoneurons of the bladder of the cat. Neurosci Lett 222, 195–198. 10.1016/s0304-3940(97)13384-5.

64. Kamijo, T.C., Karnup, S., Matsuoka, K., Kimura, S., Miyazato, M., Daugherty, S.L., Beckel, J.M., and Yoshimura, N. (2025). Characterization of optogenetically activated inhibitory inputs onto cholinergic motor neurons in the spinal dorsolateral nucleus. Physiol Rep 13, e70703. 10.14814/phy2.70703.

65. Klymko, N., Sartori, A.M., Leon, M., Seifert, C.N., Lee, R., Mathai, J.C., and Verstegen, A.M.J. (2026). “Descending Enkephalinergic neurons in Barrington’s nucleus gate sex-biased control of micturition”. Nature Communications 17, 11178. 10.1038/s41467-026-77949-4.

66. Zhang, Y., Liu, F., Yang, L., Hahm, H.J., Heitmeier, M.R., Okuda, T., Kawatani, M., Harrigan, J.T., Morrison-Rodriguez, E.C., Petukhova, A., et al. (2025). A Spinal Circuit for Modular Gating of Organ Somatosensation. bioRxiv, 2025.2008.2027.672386. 10.1101/2025.08.27.672386.

67. Verstegen, A.M.J., Vanderhorst, V., Gray, P.A., Zeidel, M.L., and Geerling, J.C. (2017). Barrington’s nucleus: Neuroanatomic landscape of the mouse "pontine micturition center". J Comp Neurol 525, 2287–2309. 10.1002/cne.24215.

68. Guyenet, P.G., and Stornetta, R.L. (2022). Rostral ventrolateral medulla, retropontine region and autonomic regulations. Auton Neurosci 237, 102922. 10.1016/j.autneu.2021.102922.

69. Li, T., Zhou, W., Ke, J., Chen, M., Wang, Z., Hayashi, L., Su, X., Jia, W., Huang, W., Wang, C.S., et al. (2025). A pontine center in descending pain control. Neuron 113, 1789–1804.e1787. 10.1016/j.neuron.2025.02.028.

70. Mori, K., Miyazato, M., and Kangawa, K. (2008). Neuromedin S: discovery and functions. Results Probl Cell Differ 46, 201–212. 10.1007/400_2007_054.

71. Sakamoto, T., Mori, K., Nakahara, K., Miyazato, M., Kangawa, K., Sameshima, H., and Murakami, N. (2007). Neuromedin S exerts an antidiuretic action in rats. Biochem Biophys Res Commun 361, 457–461. 10.1016/j.bbrc.2007.07.036.

72. Xu, J.F., Liu, L., Liu, Y., Lu, K.X., Zhang, J., Zhu, Y.J., Fang, F., and Dou, Y.N. (2024). Spinal Nmur2-positive Neurons Play a Crucial Role in Mechanical Itch. J Pain 25, 104504. 10.1016/j.jpain.2024.02.018.

73. Mori, K., Miyazato, M., Ida, T., Murakami, N., Serino, R., Ueta, Y., Kojima, M., and Kangawa, K. (2005). Identification of neuromedin S and its possible role in the mammalian circadian oscillator system. Embo j 24, 325–335. 10.1038/sj.emboj.7600526.

74. Lee, I.T., Chang, A.S., Manandhar, M., Shan, Y., Fan, J., Izumo, M., Ikeda, Y., Motoike, T., Dixon, S., Seinfeld, J.E., et al. (2015). Neuromedin s-producing neurons act as essential pacemakers in the suprachiasmatic nucleus to couple clock neurons and dictate circadian rhythms. Neuron 85, 1086–1102. 10.1016/j.neuron.2015.02.006.

75. Suzuki, S., Negoro, H., Nonaka, H., Chihara, I., Nagumo, Y., Kandori, S., Shimba, S., Kimura, K., Yanagisawa, H., and Nishiyama, H. (2026). Circadian regulation of bladder capacity and extracellular matrix variation independent of central clock-driven behavioral rhythms. Commun Biol 9. 10.1038/s42003-026-10689-9.

76. Anderson, K.D. (2004). Targeting recovery: priorities of the spinal cord-injured population. J Neurotrauma 21, 1371–1383. 10.1089/neu.2004.21.1371.

77. Simpson, L.A., Eng, J.J., Hsieh, J.T., and Wolfe, D.L. (2012). The health and life priorities of individuals with spinal cord injury: a systematic review. J Neurotrauma 29, 1548–1555. 10.1089/neu.2011.2226.

78. Sartori, A.M., Kessler, T.M., Ecclestone, H., Frings, D., Gallo, M.L., Gross, O., Hamid, R., Hentzen, C., Karsenty, G., Musco, S., et al. (2026). European Association of Urology Guidelines on Neuro-urology: Summary of the 2026 Update. Eur Urol 90, 241–253. 10.1016/j.eururo.2026.04.012.

79. Wang, Q., McGovern, A.E., Kyloh, M., Rychkov, G., Spencer, N.J., Mazzone, S.B., Brierley, S.M., and Harrington, A.M. (2025). Splanchnic and Pelvic Spinal Afferent Pathways Relay Sensory Information From the Mouse Colorectum Into Distinct Brainstem Circuits. J Neurochem 169, e70211. 10.1111/jnc.70211.

80. de Groat, W.C., and Yoshimura, N. (2010). Changes in afferent activity after spinal cord injury. Neurourol Urodyn 29, 63–76. 10.1002/nau.20761.

81. Sartori, A.M., Hofer, A.S., Scheuber, M.I., Rust, R., Kessler, T.M., and Schwab, M.E. (2022). Slow development of bladder malfunction parallels spinal cord fiber sprouting and interneurons’ loss after spinal cord transection. Exp Neurol 348, 113937. 10.1016/j.expneurol.2021.113937.

82. Schneider, M.P., Sartori, A.M., Ineichen, B.V., Moors, S., Engmann, A.K., Hofer, A.S., Weinmann, O., Kessler, T.M., and Schwab, M.E. (2019). Anti-Nogo-A Antibodies As a Potential Causal Therapy for Lower Urinary Tract Dysfunction after Spinal Cord Injury. J Neurosci 39, 4066–4076. 10.1523/jneurosci.3155-18.2019.

83. Hou, S., Duale, H., Cameron, A.A., Abshire, S.M., Lyttle, T.S., and Rabchevsky, A.G. (2008). Plasticity of lumbosacral propriospinal neurons is associated with the development of autonomic dysreflexia after thoracic spinal cord transection. J Comp Neurol 509, 382–399. 10.1002/cne.21771.

84. Kadekawa, K., Yoshimura, N., Majima, T., Wada, N., Shimizu, T., Birder, L.A., Kanai, A.J., de Groat, W.C., Sugaya, K., and Yoshiyama, M. (2016). Characterization of bladder and external urethral activity in mice with or without spinal cord injury--a comparison study with rats. Am J Physiol Regul Integr Comp Physiol 310, R752–758. 10.1152/ajpregu.00450.2015.

85. Shimizu, N., Saito, T., Wada, N., Hashimoto, M., Shimizu, T., Kwon, J., Cho, K.J., Saito, M., Karnup, S., de Groat, W.C., and Yoshimura, N. (2023). Molecular Mechanisms of Neurogenic Lower Urinary Tract Dysfunction after Spinal Cord Injury. Int J Mol Sci 24. 10.3390/ijms24097885.

86. Sievert, K.D., Amend, B., Gakis, G., Toomey, P., Badke, A., Kaps, H.P., and Stenzl, A. (2010). Early sacral neuromodulation prevents urinary incontinence after complete spinal cord injury. Ann Neurol 67, 74–84. 10.1002/ana.21814.

87. Herrity, A.N., Williams, C.S., Angeli, C.A., Harkema, S.J., and Hubscher, C.H. (2018). Lumbosacral spinal cord epidural stimulation improves voiding function after human spinal cord injury. Sci Rep 8, 8688. 10.1038/s41598-018-26602-2.

88. Abdelkhalek, A.S., Youssef, H.A., Saleh, A.S., Bollen, P., and Zvara, P. (2021). Anesthetic protocols for urodynamic studies of the lower urinary tract in small rodents-A systematic review. PLoS One 16, e0253192. 10.1371/journal.pone.0253192.

89. Verstegen, A.M., Tish, M.M., Szczepanik, L.P., Zeidel, M.L., and Geerling, J.C. (2020). Micturition video thermography in awake, behaving mice. J Neurosci Methods 331, 108449. 10.1016/j.jneumeth.2019.108449.

