## Supplementary Figures S1-S14 for "A Spinal Circuit Safeguarding Urinary Continence"

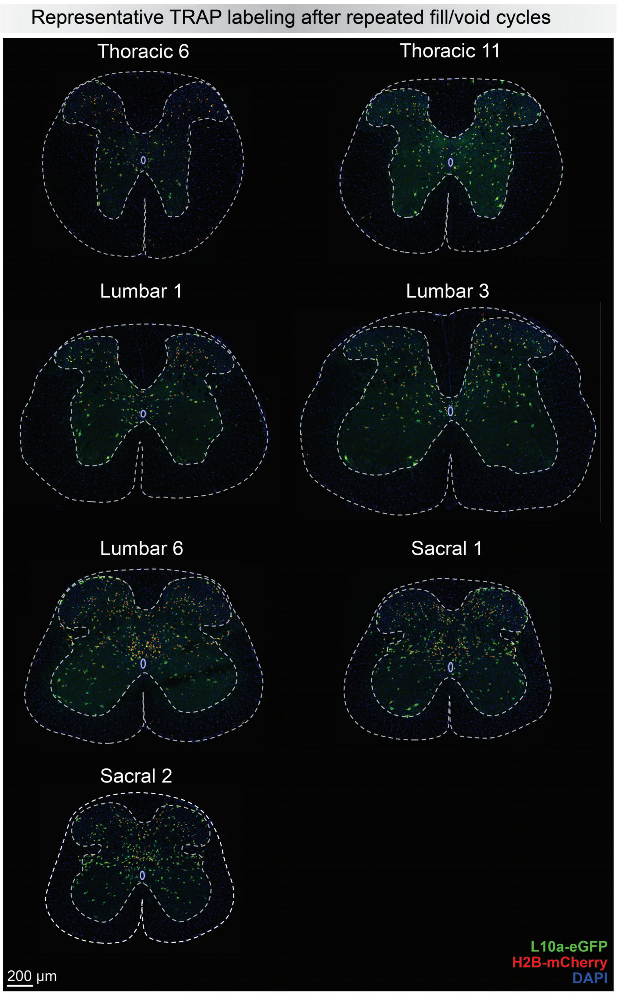


**Figure S1. Rostrocaudal distribution of TRAP-labeled neurons following repeated bladder filling and voiding, related to Figure 1.**
Representative transverse spinal cord sections from thoracic (T6 and T11), lumbar (L1, L3, and L6) and sacral (S1 and S2) levels after repeated bladder filling and voiding cycles during cystometry (n = 3 mice, corresponding to the cohort in Figure 1). L10a-eGFP, green; H2B-mCherry, red; DAPI, blue. Dashed lines delineate spinal cord boundaries and gray matter. Scale bar, 200 µm.

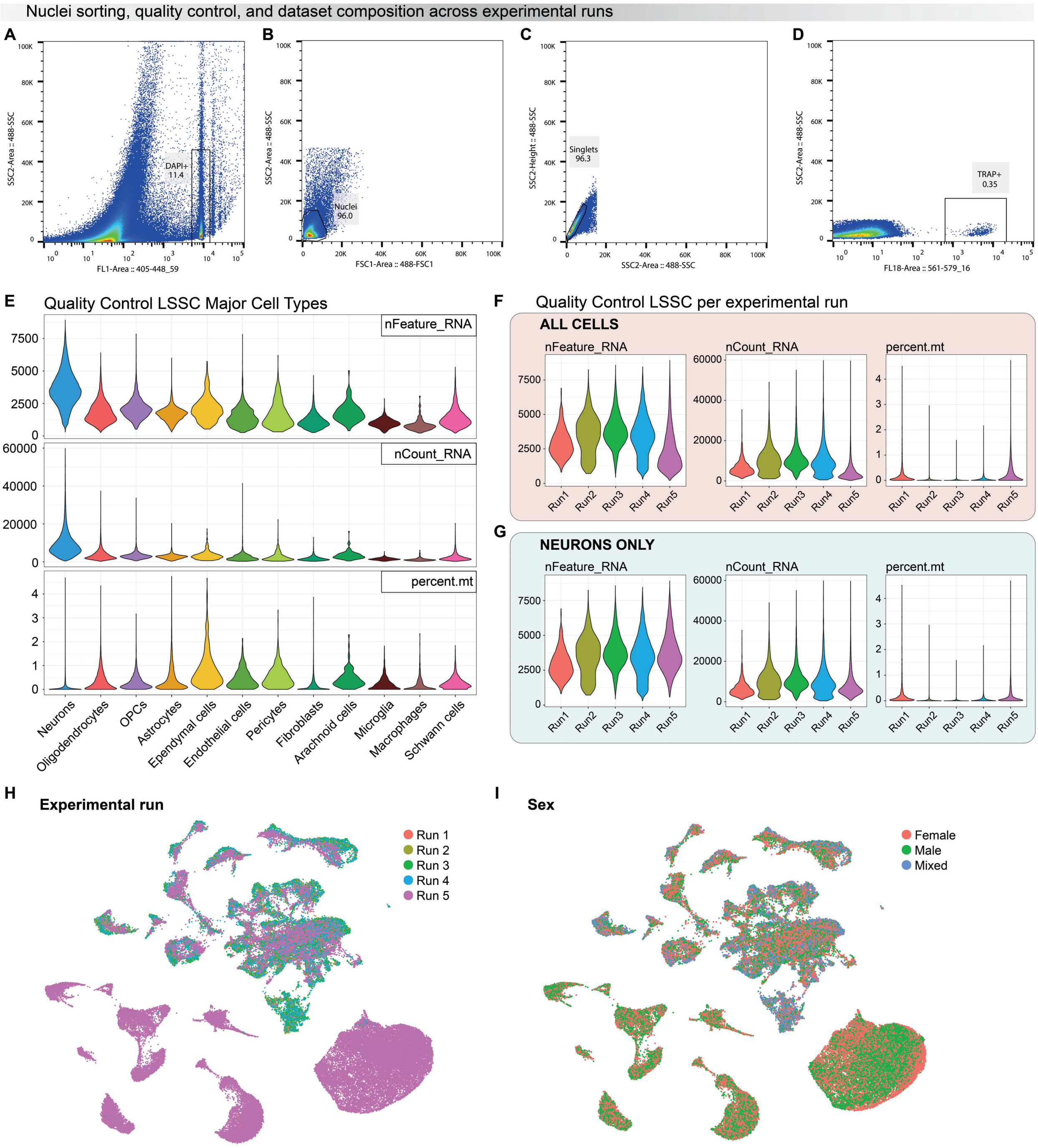



**Figure S2. Fluorescence-activated nuclei sorting, quality control, and dataset composition of the lumbosacral spinal cord atlas, related to Figure 1.**

**(A-D)** Representative fluorescence-activated nuclei sorting (FANS) gating strategy for a TRAP-labeled sample. DAPI-positive nuclei were identified by fluorescence intensity (**A**), followed by selection of nuclei based on forward and side scatter (**B**) and exclusion of aggregates by singlet gating (**C**). Activity-tagged $TRAP^+$ nuclei were subsequently selected based on mCherry fluorescence (**D**). Numbers indicate the percentage of events relative to the respective parent population.

**(E)** Violin plots showing the distribution of detected genes (nFeature_RNA), total UMI counts (nCount_RNA), and percentage of mitochondrial transcripts (percent.mt) across the major cell classes of the lumbosacral spinal cord snRNA-seq atlas.

**(F and G)** Distribution of the same quality-control metrics across the five experimental runs for all nuclei (**F**) and neuronal nuclei only (**G**). Violin widths represent the relative density of nuclei at each value.

**(H and I)** UMAP representations of the integrated lumbosacral spinal cord atlas, colored according to experimental run (**H**) and sex (**I**). Female and male indicate samples derived exclusively from mice of the respective sex, whereas mixed indicates samples containing nuclei from both male and female mice. The snRNA-seq atlas comprised 84,669 nuclei from 13 sequencing samples derived from 67 mice (34 males, 33 females).

### Quality control, composition, and TRAP enrichment of the lumbosacral neuronal atlas

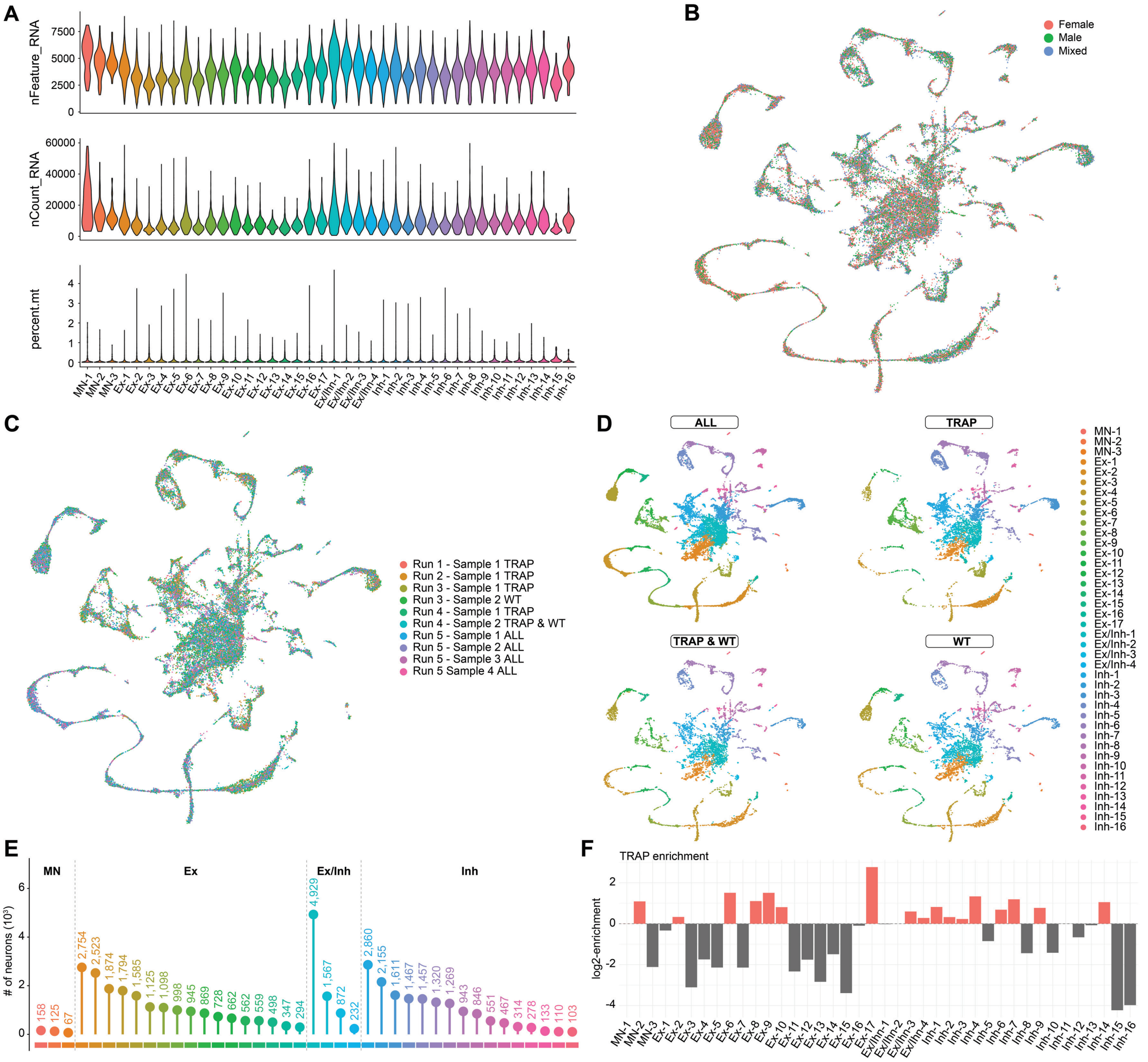



**Figure S3. Quality control, composition, and TRAP enrichment of the lumbosacral neuronal atlas, related to Figure 2.**

**(A)** Violin plots showing the distribution of detected genes (nFeature_RNA), total UMI counts (nCount_RNA), and percentage of mitochondrial transcripts (percent.mt) across neuronal subpopulations in the mouse lumbosacral spinal cord (13 sequencing samples derived from 67 mice). Violin widths represent the relative density of nuclei at each value.

**(B and C)** UMAP representations of the integrated neuronal atlas, colored according to sex (**B**) and experimental run and sample (**C**).

**(D)** UMAP representations of neuronal subpopulations separated by nuclei isolation strategy (ALL, TRAP, TRAP & WT, and WT), colored according to neuronal identity.

**(E)** Number of neuronal nuclei assigned to each of the 40 neuronal subpopulations, comprising 3 motor neuron (MN), 17 excitatory (Ex), 4 mixed excitatory/inhibitory (Ex/Inh), and 16 inhibitory (Inh) clusters.

**(F)** $Log_2$ enrichment of TRAP-labeled nuclei across neuronal subpopulations. Positive values (red) indicate enrichment, whereas negative values (gray) indicate depletion, relative to control nuclei.

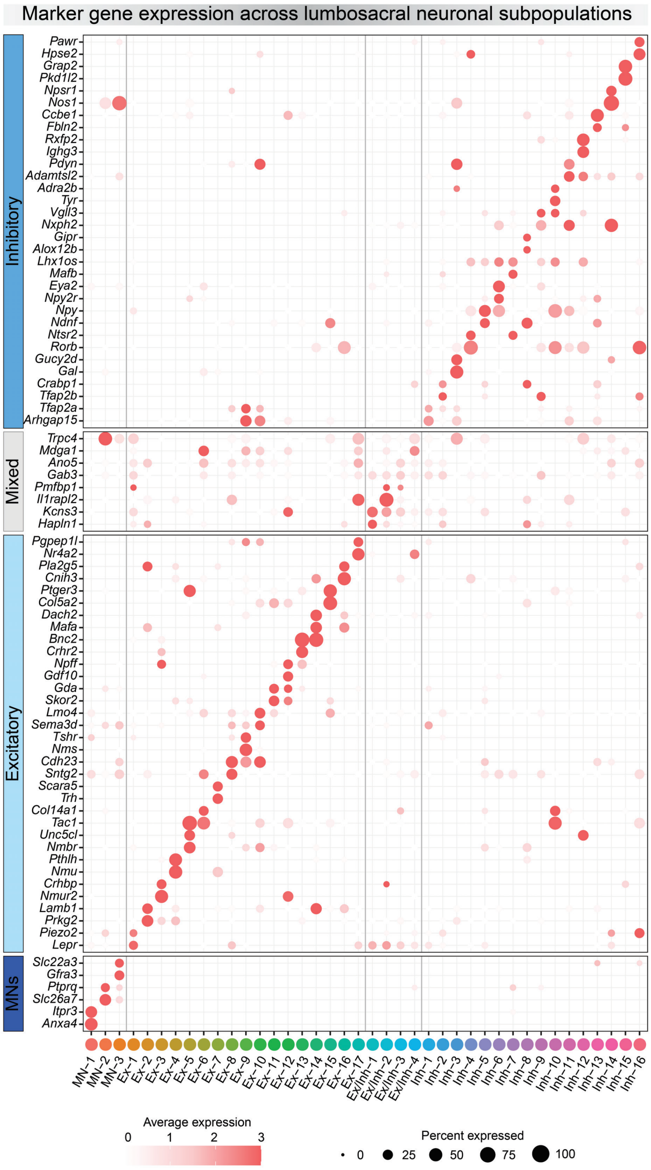



**Figure S4. Marker gene expression across lumbosacral neuronal subpopulations, related to Figure 2.**
Dot plot showing the expression of selected marker genes across the 40 neuronal subpopulations identified in the lumbosacral spinal cord snRNA-seq atlas, grouped into motor neurons (MN), excitatory neurons, mixed excitatory/inhibitory neurons, and inhibitory neurons. Dot size represents the percentage of nuclei expressing each gene, while color indicates the scaled average expression within each neuronal subpopulation.

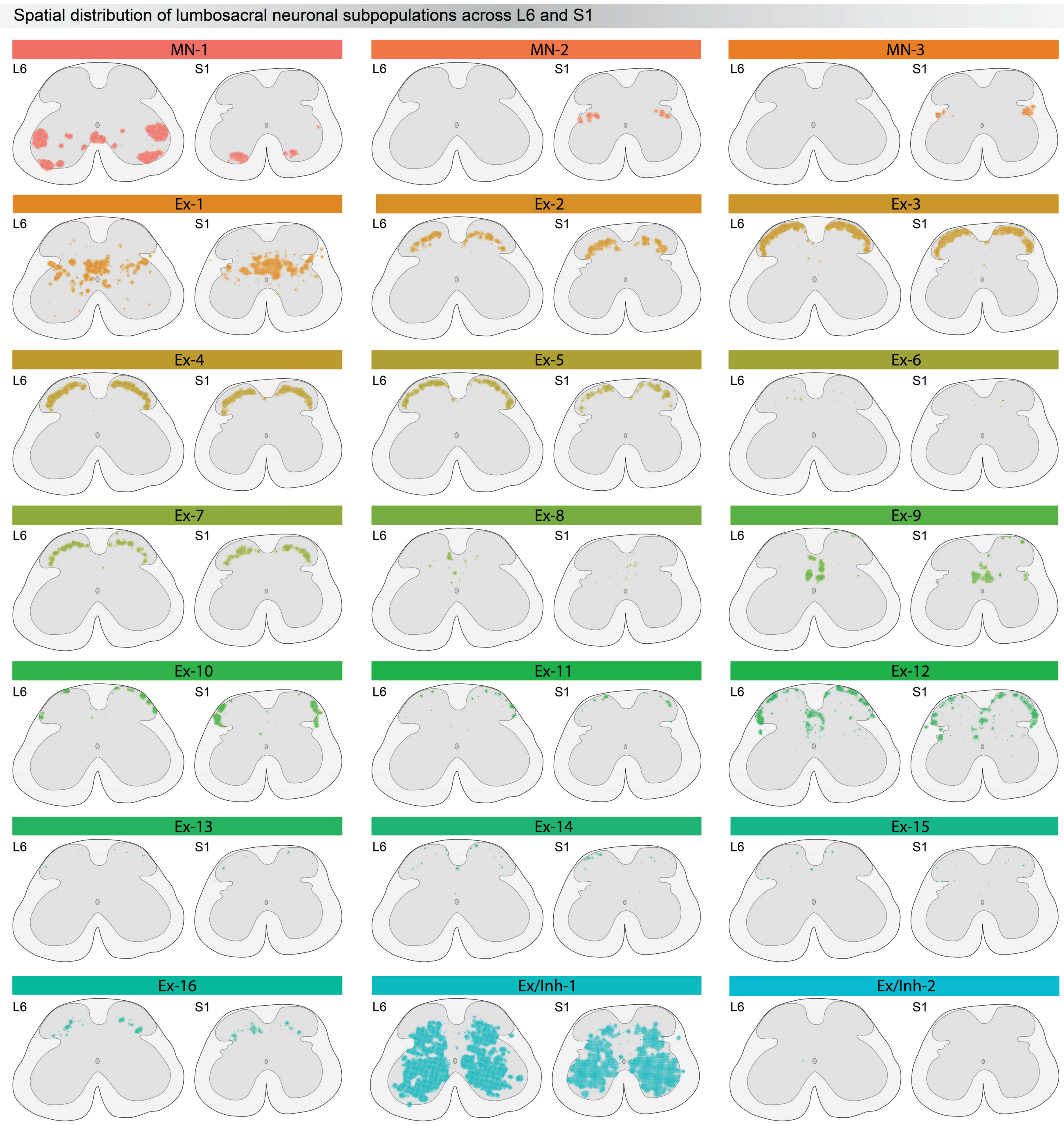


**Figure S5.** Continued on next page.

**Figure S5.** Continued.

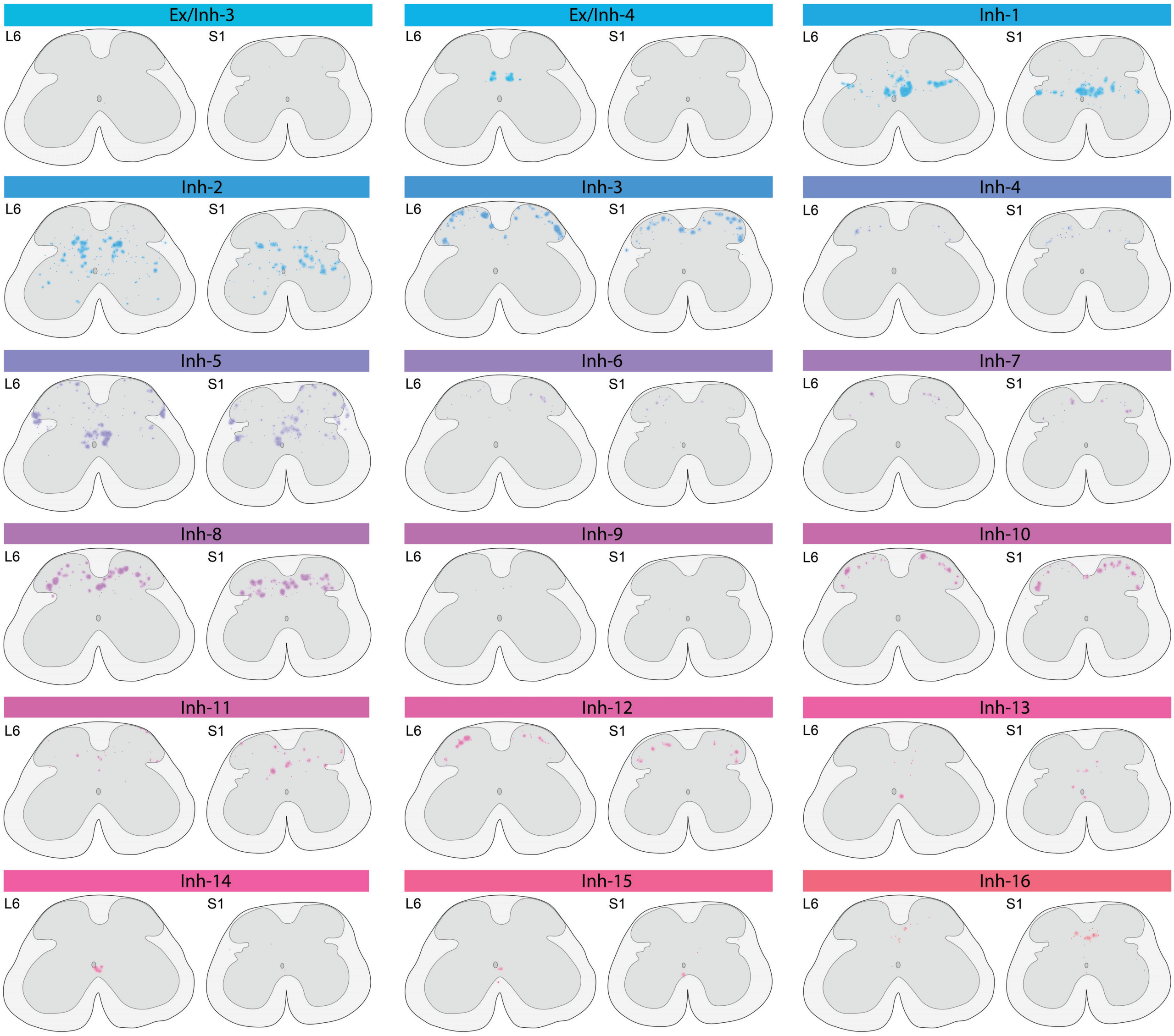



**Figure S5. Spatial distribution of lumbosacral neuronal subpopulations across L6 and S1, related to Figure 2.**
Spatial maps showing the distribution of the 40 neuronal subpopulations identified in the lumbosacral spinal cord snRNA-seq atlas, including motor neurons (MN), excitatory neurons (Ex), mixed excitatory/inhibitory neurons (Ex/Inh), and inhibitory neurons (Inh). Representative transverse sections from lumbar 6 (L6) and sacral 1 (S1) showing the spatial distribution of neuronal subpopulations for which a corresponding population was identified in the Visium HD dataset (Visium HD cohort: 18 sections from $n = 6$ mice, 3 males and 3 females). Colored points represent Visium HD bins assigned to each neuronal subpopulation through reference-based label transfer, while density distributions illustrate their relative spatial concentration within the spinal cord.

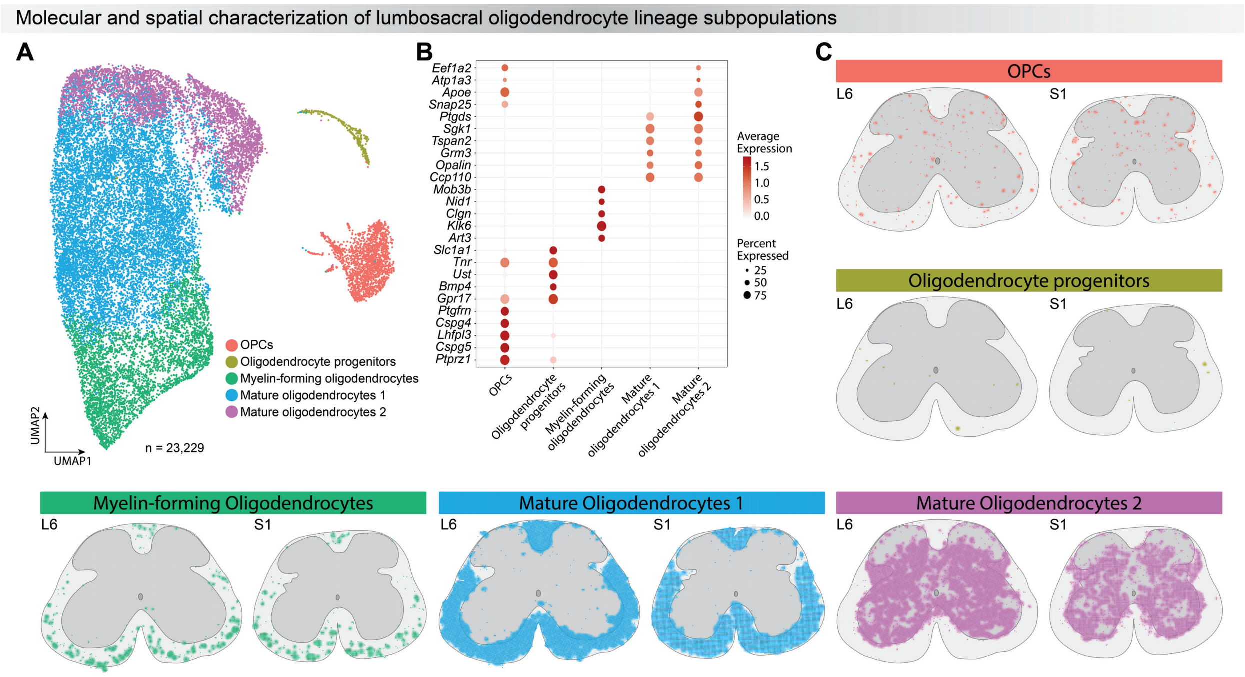



**Figure S6. Molecular and spatial characterization of oligodendrocyte-lineage subpopulations in the lumbosacral spinal cord, related to Figure 2.**

**(A)** UMAP representation of 23,229 oligodendrocyte-lineage nuclei from the lumbosacral spinal cord snRNA-seq atlas, colored according to five identified subpopulations: oligodendrocyte precursor cells (OPCs), oligodendrocyte progenitors, myelin-forming oligodendrocytes, and two populations of mature oligodendrocytes.

**(B)** Dot plot showing the expression of selected marker genes across oligodendrocyte-lineage subpopulations. Dot size represents the percentage of nuclei expressing each gene, while color indicates scaled average expression.

**(C)** Spatial distribution and density of the five oligodendrocyte-lineage subpopulations in representative lumbar 6 (L6) and sacral 1 (S1) spinal cord sections. Spatial maps show Visium HD bins assigned to each subpopulation through reference-based label transfer, illustrating their relative spatial distributions within the spinal cord.

The snRNA-seq data were derived from four sequencing samples from six mice (three males and three females; Run 5). The Visium HD spatial data included 18 sections from six mice (three females and three males).

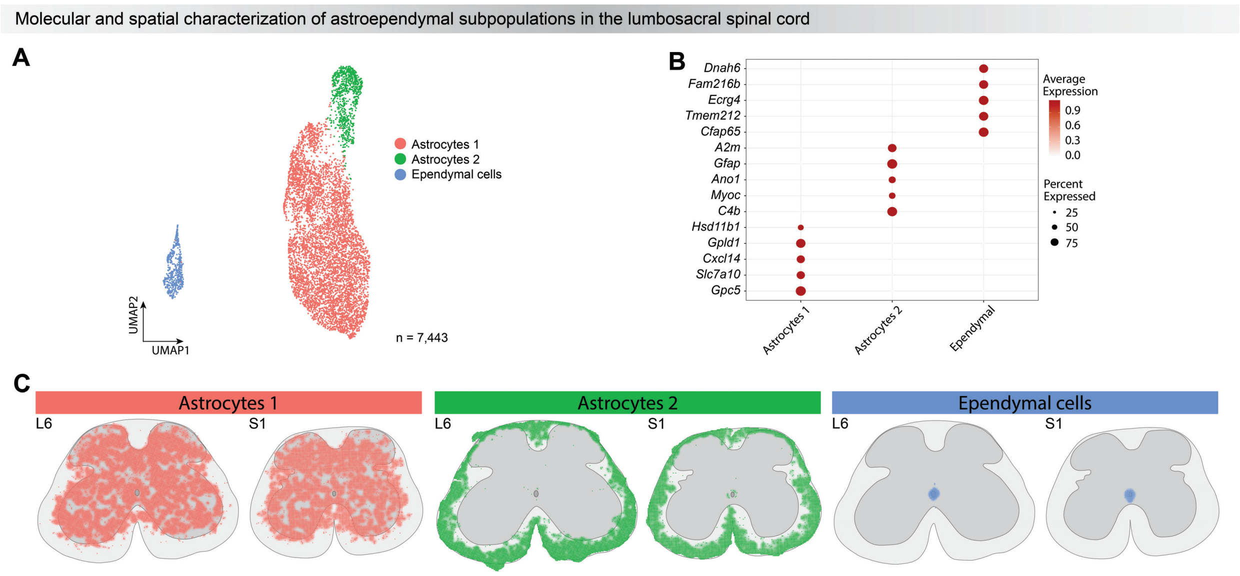


**Figure S7. Molecular and spatial characterization of astroependymal subpopulations in the lumbosacral spinal cord, related to Figure 2.**

**(A)** UMAP representation of 7,443 astroependymal nuclei from the lumbosacral spinal cord snRNA-seq atlas, colored according to three identified subpopulations: astrocytes 1, astrocytes 2, and ependymal cells.

**(B)** Dot plot showing the expression of selected marker genes across astroependymal subpopulations. Dot size represents the percentage of nuclei expressing each gene, while color indicates scaled average expression.

**(C)** Spatial distribution and density of the three astroependymal subpopulations in representative lumbar 6 (L6) and sacral 1 (S1) spinal cord sections. Spatial maps show Visium HD bins assigned to each subpopulation through reference-based label transfer, illustrating their relative spatial distributions within the spinal cord.

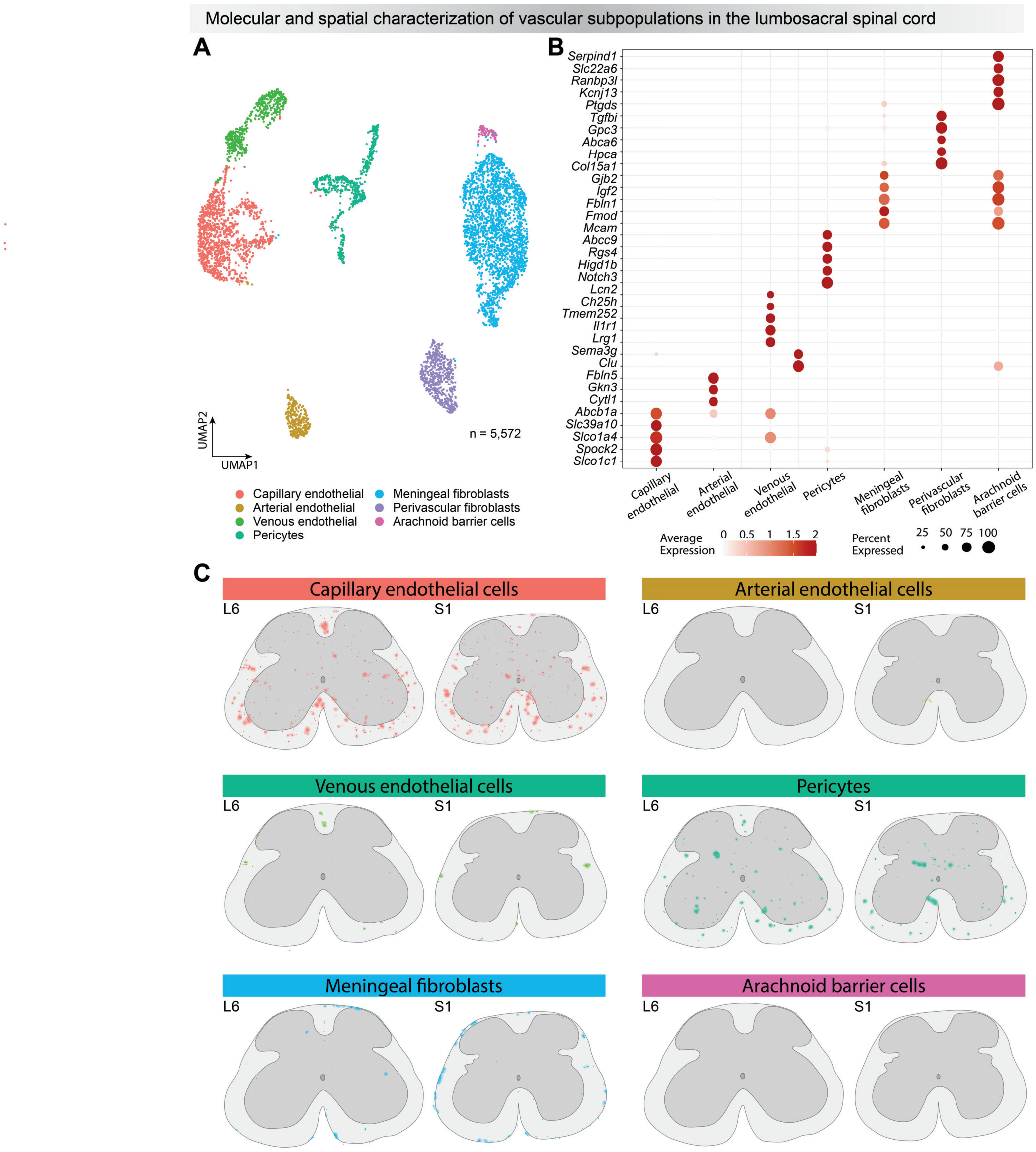


**Figure S8. Molecular and spatial characterization of vascular subpopulations in the lumbosacral spinal cord, related to Figure 2.**

**(A)** UMAP representation of 5,572 vascular-associated nuclei from the lumbosacral spinal cord snRNA-seq atlas, colored according to seven identified subpopulations: capillary, arterial and venous endothelial cells, pericytes, meningeal fibroblasts, perivascular fibroblasts, and arachnoid barrier cells.

**(B)** Dot plot showing the expression of selected marker genes across vascular subpopulations. Dot size represents the percentage of nuclei expressing each gene, while color indicates scaled average expression.

**(C)** Spatial distribution and density of vascular subpopulations in representative lumbar 6 (L6) and sacral 1 (S1) spinal cord sections. Colored points represent Visium HD bins assigned to each subpopulation through reference-based label transfer, while density distributions illustrate their relative spatial concentration within the spinal cord.

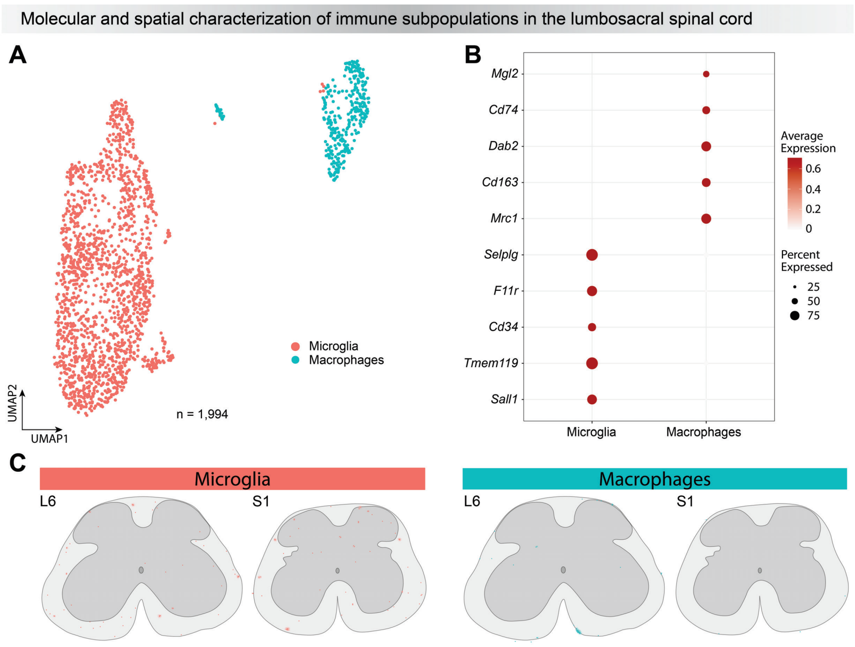


**Figure S9. Molecular and spatial characterization of immune subpopulations in the lumbosacral spinal cord, related to Figure 2**

**(A)** UMAP representation of 1,994 immune nuclei from the lumbosacral spinal cord snRNA-seq atlas, colored according to two identified subpopulations: microglia and macrophages.

**(B)** Dot plot showing the expression of selected marker genes distinguishing microglia and macrophages. Dot size represents the percentage of nuclei expressing each gene, while color indicates average expression.

**(C)** Spatial distribution and density of microglia and macrophages in representative lumbar 6 (L6) and sacral 1 (S1) spinal cord sections. Spatial maps show Visium HD bins assigned to each immune subpopulation through reference-based label transfer, illustrating their relative spatial distributions within the spinal cord.

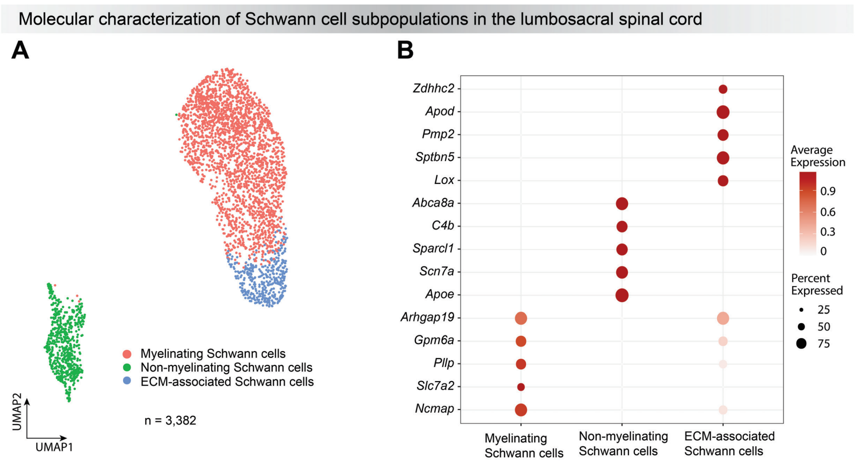



**Figure S10. Molecular characterization of Schwann cell subpopulations in the lumbosacral spinal cord, related to Figure 2.**

**(A)** UMAP representation of 3,382 Schwann cell nuclei from the lumbosacral spinal cord snRNA-seq atlas, colored according to three identified subpopulations: myelinating Schwann cells, non-myelinating Schwann cells, and extracellular matrix (ECM)-associated Schwann cells.

**(B)** Dot plot showing the expression of selected marker genes across Schwann cell subpopulations. Dot size represents the percentage of nuclei expressing each gene, while color indicates average expression.

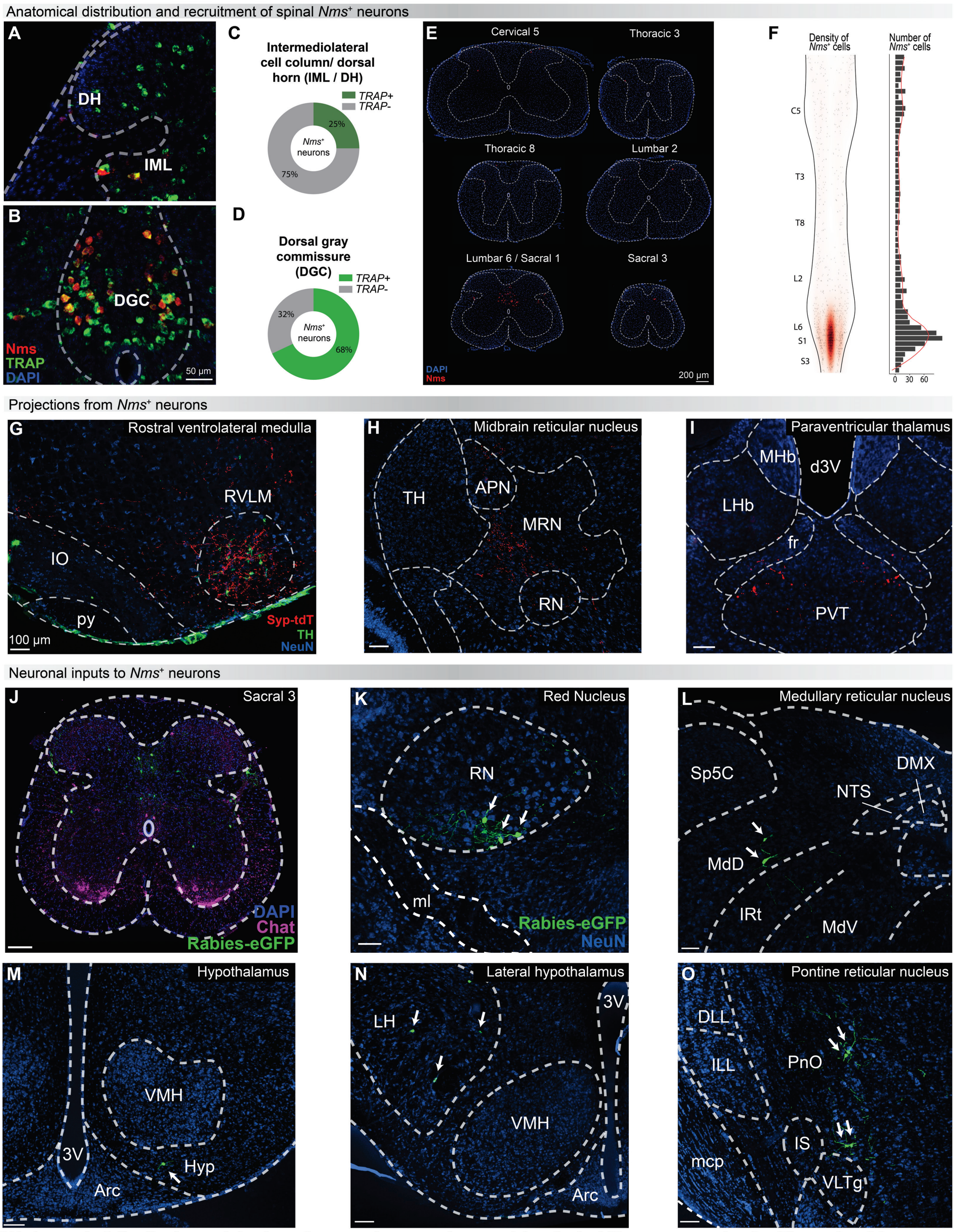



**Figure S11. Anatomical distribution, activity-dependent recruitment, and connectivity of spinal *Nms*$^+$ neurons, related to Figures 2 and 3.**

**(A and B)** Representative L6-S1 spinal cord sections showing *Nms*$^+$ neurons (red), TRAP-labeled neurons (green), and DAPI (blue) in the intermediolateral cell column/dorsal horn (IML/DH; **A**) and dorsal gray commissure (DGC; **B**).

**(C and D)** Proportion of *Nms*$^+$ neurons co-labeled with TRAP in the IML/DH (**C**) and DGC (**D**), quantified from four spinal cord sections (two sections per mouse, n = 2 mice).

**(E)** Representative transverse spinal cord sections showing the rostrocaudal distribution of *Nms*$^+$ neurons (red) across cervical, thoracic, lumbar, and sacral levels. DAPI, blue.

**(F)** Rostrocaudal spatial density and number of *Nms*$^+$ neurons along the spinal cord, highlighting their enrichment in the lumbosacral region. Images and quantification in E and F are from one representative spinal cord, with similar distributions observed in three mice.

**(G-I)** Representative sections showing SyP-tdT-labeled projections from L6-S1 *Nms*$^+$ neurons to the rostral ventrolateral medulla (**G**), midbrain reticular and pretectal regions (**H**), and thalamic nuclei (**I**). Anterograde tracing was performed in n = 4 mice. SyP-tdT, red; NeuN, blue; Tyrosine hydroxylase, green.

**(J)** Representative S3 spinal cord section showing the rabies tracing injection site. Rabies-eGFP, green; ChAT, magenta; DAPI, blue.

**(K-O)** Representative rabies-labeled neurons in the red nucleus (**K**), medullary reticular nucleus (**L**), hypothalamus (**M**), lateral hypothalamus (**N**), and pontine reticular nucleus (**O**).

Monosynaptic retrograde tracing was performed in n = 4 mice. Rabies-eGFP, green; NeuN, blue. White arrows indicate rabies-labeled neurons, and dashed lines delineate anatomical boundaries. Scale bars, 50 µm (A, B), 200 µm (E), and 100 µm (G-O). APN, anterior pretectal nucleus; Arc, arcuate hypothalamic nucleus; CC, central canal; DGC, dorsal gray commissure; DH, dorsal horn; DLL, dorsal nucleus of the lateral lemniscus; DMX, dorsal motor nucleus of the vagus nerve; fr, fasciculus retroflexus; Hyp, hypothalamus; ILL, intermediate nucleus of the lateral lemniscus; IML, intermediolateral cell column; IO, inferior olivary complex; IRt, intermediate reticular nucleus; IS, inferior salivatory nucleus; LH, lateral hypothalamic area; LHb, lateral habenula; mcp, middle cerebellar peduncle; MdD, dorsal medullary reticular nucleus; MdV, ventral medullary reticular nucleus; MHb, medial habenula; ml, medial lemniscus; MRN, midbrain reticular nucleus; NTS, nucleus of the solitary tract; PnO, oral pontine reticular nucleus; PVT, paraventricular nucleus of the thalamus; py, pyramidal tract; RN, red nucleus; RVLM, rostral ventrolateral medulla; Sp5C, caudal spinal trigeminal nucleus; TH, thalamus; VLTg, ventrolateral tegmental area; VMH, ventromedial hypothalamus; 3V, third ventricle.

Progressive disruption of LUT function following silencing of *Nms*$^+$ neurons

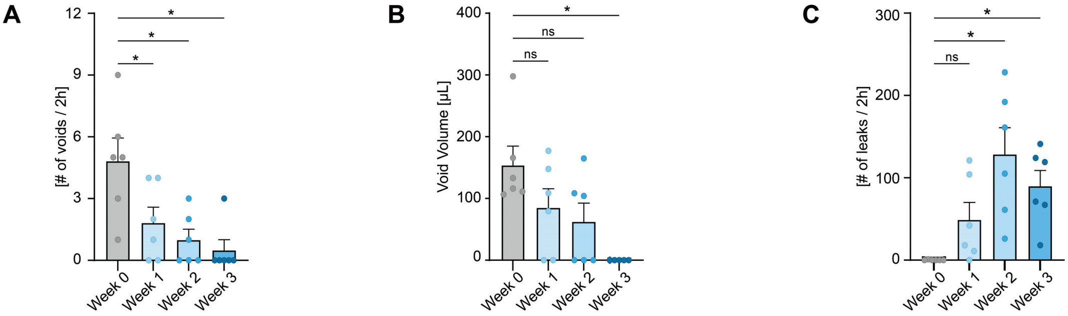


**Figure S12. Progressive disruption of urinary continence following silencing of lumbosacral *Nms*$^+$ neurons, related to Figure 4.**

**(A)** Number of voids before (week 0) and at 1, 2, and 3 weeks after TeTxLC-mediated silencing of L6-S1 *Nms*$^+$ neurons ($n = 6$ mice, 4 males and 2 females; repeated-measures one-way ANOVA with Geisser–Greenhouse correction, $F(1.292, 6.461) = 12.34$, $p = 0.0090$). Dunnett-adjusted p values versus baseline were 0.0400, 0.0230, and 0.0360 at weeks 1, 2, and 3, respectively.

**(B)** Average void volume across the same time points ($n = 6$ mice, except at week 3, where one measurement was excluded using ROUT outlier detection, $Q = 1\%$; mixed-effects model with Geisser–Greenhouse correction, $F(1.593, 10.39) = 5.348$, $p = 0.0133$). Dunnett-adjusted p values versus baseline were 0.4436, 0.2780, and 0.0264 at weeks 1, 2, and 3, respectively.

**(C)** Number of urinary leaks across the same time points ($n = 6$ mice; repeated-measures one-way ANOVA with Geisser–Greenhouse correction, $F(1.835, 9.177) = 11.69$, $p = 0.0034$). Dunnett-adjusted p values versus baseline were 0.1422, 0.0235, and 0.0118 at weeks 1, 2, and 3, respectively.

Data in (A-C) are from the same cohort as in Figure 4. Individual points represent mice, and bars show mean ± SEM. Multiple comparisons were performed using Dunnett’s test, comparing each post-injection time point with baseline (week 0). *$p < 0.05$; ns, not significant.

Optogenetic activation of lumbosacral *Nms*$^{+}$ neurons drives frequency-dependent EUS activity

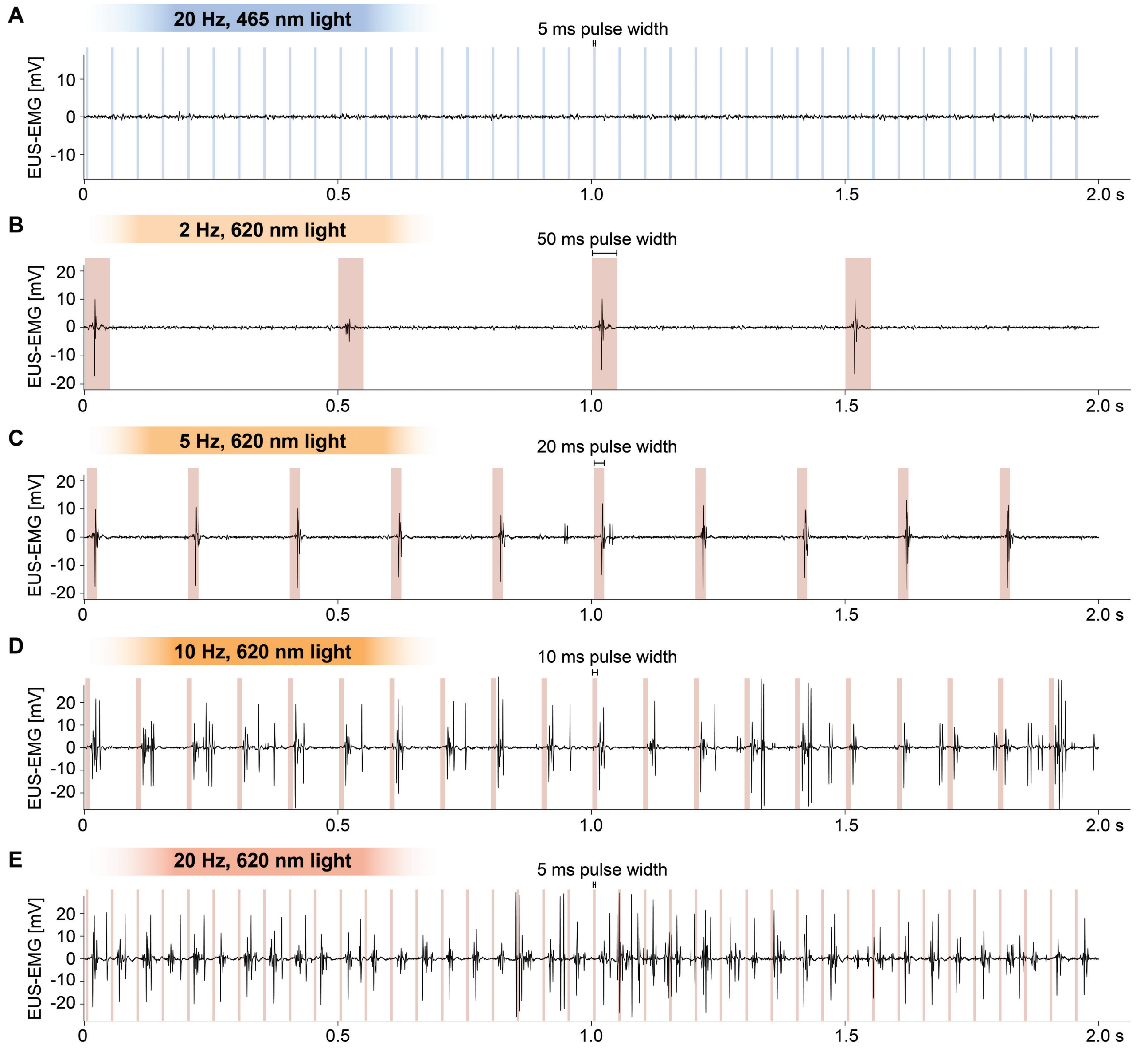



**Figure S13. Optogenetic activation of lumbosacral *Nms*$^{+}$ neurons drives frequency-dependent external urethral sphincter activity, related to Figure 6.**

**(A-E)** Representative external urethral sphincter electromyography (EUS-EMG) recordings during optogenetic stimulation of L6–S1 *Nms*$^{+}$ neurons in urethane-anesthetized mice (n = 7 male mice; control recordings available from n = 6 mice). Traces show responses to 465-nm control light at 20 Hz (**A**) and 620-nm stimulation at 2 Hz (**B**), 5 Hz (**C**), 10 Hz (**D**), and 20 Hz (**E**). Shaded vertical regions indicate light pulses, with pulse widths of 5 ms (A and E), 50 ms (B), 20 ms (C), and 10 ms (D).

#### Inhibitory lumbosacral neurons project to the dorsolateral nucleus

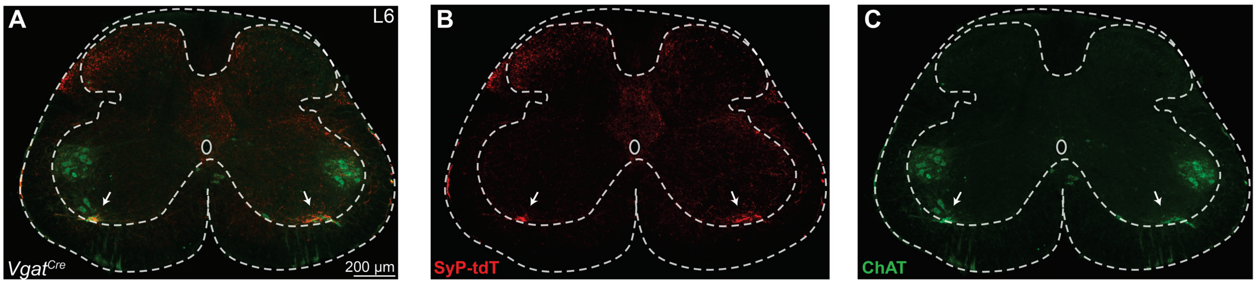


**Figure S14. Inhibitory lumbosacral neurons project to the dorsolateral motor nucleus, related to Figure 3.**
**(A-C)** Representative fluorescence images of a transverse L6 spinal cord section showing DIO-synaptophysin-tdTomato-labeled projections (red) following spinal injection of a Cre-dependent viral vector in $Vgat^{Cre}$ mice. Cholinergic neurons were identified by ChAT immunostaining (green). Merged (**A**) and individual fluorescence channels (**B** and **C**) show synaptophysin-labeled boutons in close apposition to $ChAT^{+}$ motor neurons within the dorsolateral nucleus (arrows). Similar projection patterns were observed in all three mice examined (n = 3).
Dashed lines delineate spinal cord and gray matter boundaries. Scale bar, 200 µm (A-C).
